# Kupffer-like macrophages sustain dengue virus infection in human liver organoids

**DOI:** 10.64898/2026.12.09.772571

**Authors:** Pallarés Horacio Martin, Wang Yan, Javier Jose Emmanuel, Castellano Luciana Andrea, Huang Shengping, Wu Di, Zhang Ning, Zhuzhunadze Nino, Maddera Cindy, McKinney Sean, Scott Allison, Zhao Chongbei, Bazzini Ariel Alejandro

**Affiliations:** Stowers Institute for Medical Research, 1000 E 50th Street, Kansas City, MO 64110, USA; Creative Data Solutions, Vanderbilt Center for Stem Cell Biology, Vanderbilt University, 2213 Garland Avenue, Nashville, TN 37232, USA; Core Research Infrastructure, The University of Kansas, 1450 Jayhawk Blvd, Lawrence, KS 66045, USA; Department of Molecular and Integrative Physiology, University of Kansas Medical Center, 3901 Rainbow Blvd, Kansas City, KS 66160, USA

**Keywords:** Dengue virus, liver organoid, Kupffer cells, bystander response, antiviral screening

## Abstract

Dengue virus (DENV) infection frequently involves the liver, yet what the virus does to human liver tissue is hard to establish: patients differ in comorbidity, infection timing and immune history, and cell lines offer experimental control without tissue complexity. Liver organoids models provide both, but not been to study infection in the presence of the liver’s resident macrophages, Kupffer cells, which can be infected by DENV and shape the local immune response. We generated isogenic human iPSC-derived liver organoids differing only in the presence of Kupffer-like macrophages. We generated isogenic human iPSC-derived liver organoids differing only in the presence of Kupffer-like macrophages. Single-cell RNA sequencing revealed that DENV-2 drives these macrophages into opposing states: infected cells producing interferons and proinflammatory cytokines, and largely uninfected bystanders acquiring an anti-inflammatory program. Despite this stronger interferon and inflammatory response, macrophage-containing organoids showed higher infection of hepatic cells and sustained infectious virus for days after macrophage-free organoids had cleared it. The four DENV serotypes differed in their capacity to sustain a productive infection, and a DENV-2/mScarlet reporter converted the system into a live antiviral platform. Liver-resident Kupffer-like macrophages therefore sustain, rather than restrict, DENV infection.

**Highlights:**

- Isogenic liver organoids isolate the contribution of resident macrophages
- Infected Kupffer-like cells turn inflammatory; bystanders become anti-inflammatory
- Macrophages sustain dengue virus infection despite a stronger interferon response
- An mScarlet dengue virus reporter enables real-time antiviral screening in organoids cultured in a 384-well plate

## Introduction

Dengue virus (DENV) is the most prevalent mosquito-borne viral pathogen of humans. Four antigenically distinct serotypes (DENV-1 to DENV-4) circulate across tropical and subtropical regions, transmitted between people by *Aedes aegypti* and *Aedes albopictus* mosquitoes ^1,2^. Most infections are asymptomatic or self-limited, yet a subset progresses to severe dengue, characterized by vascular leakage, thrombocytopenia, bleeding, shock and, in some cases, multi-organ failure, with the liver among the most frequently and severely affected organs ^3–5^. Primary infection confers durable immunity to the infecting serotype but not to the remaining three, and secondary infection with a heterologous serotype raises the risk of severe disease through antibody-dependent enhancement ^6^.

Cell culture has carried much of what we know about DENV replication and innate sensing. For example, the synergistic contribution of RIG-I, MDA5 and TLR3 to the restriction of DENV was defined in human hepatoma cells ^7^. However, transformed and tumour-derived lines are frequently selected for permissiveness and carry defects in innate immune signalling ^8–10^, and they present a single cell type stripped of the architecture and cellular crosstalk of a tissue. Patients provide the authentic disease but are poorly suited to mechanism: individuals differ in genetic background and comorbidity, the time of infection is rarely known, and prior exposure to other serotypes is usually undocumented. Serotype and immune history are consequently confounded, and clinical studies disagree about which serotype is most strongly associated with liver injury, or whether the differences reflect the virus serotype rather than comorbidity, host genetics or epidemiological setting ^4,5,11^. Animal models remove some of this variability at the cost of species relevance. Immunocompetent mice are poorly permissive for DENV. The viral nonstructural protein 5 (NS5), beyond its role as the viral RNA polymerase, drives evasion of the innate antiviral response by triggering degradation of the interferon signaling factor STAT2. Critically, NS5 binds and targets the human but not mouse STAT2 ^12^, and mouse STAT2 restricts early DENV replication *in vivo* ^13^. Most *in vivo* studies therefore rely on interferon-receptor-deficient animals that cannot report an intact antiviral response ^14,15^.

Primary human cells sit closer to the disease and remain partial in a different way. DENV infects immune cells including monocytes and macrophages, and monocytes derived from peripheral blood mononuclear cells (PBMCs) have therefore been widely used to study DENV. Monocytes and monocyte-derived macrophages support productive infection and secrete a hierarchy of innate cytokines and chemokines ^16,17^, although they are difficult to infect in the absence of enhancing antibody ^18^ and their responses vary substantially between donors ^19^. Among the tissue macrophages relevant to dengue, Kupffer cells, the liver-resident macrophages, are of particular interest given the prominence of liver injury: primary human Kupffer cells support only abortive DENV infection while still producing proinflammatory cytokines ^20^. Each of these systems examines one cell type in isolation from the tissue in which it normally operates.

The liver is among the tissues where this gap is most consequential. Liver involvement is common in DENV infection and ranges from mild transaminase elevation to hepatitis and acute liver failure, with hepatic enzymes peaking around days 6 to 7 of illness ^3^. Transaminase levels track disease severity ^21^, and acute liver failure, although uncommon (occurring in approximately 2% of dengue patients and 17% of those with severe dengue), carries a mortality of about 47% ^22^. In fatal cases, viral antigen and negative-strand replication intermediates are detected in hepatocytes, endothelial cells and Kupffer cells ^23^. Kupffer cells maintain a tolerogenic, anti-inflammatory program at steady state that limits responses to gut-derived antigens ^24,25^. Because these cells are themselves infected in fatal cases, the encounter does not end simply in restriction. Whether the tolerogenic program is sustained on encountering DENV, allowing replication to continue, or gives way to a proinflammatory state that drives hepatic damage and possibly clearance, has remained untested in intact human tissue. Liver injury in dengue fever is attributed to several interrelated mechanisms acting at once including direct viral cytotoxicity, immune-mediated damage, hypoxic injury from vascular leakage and reduced perfusion, and metabolic stress ^26^, and no single-cell-type system can separate them.

Human induced pluripotent stem cell (hiPSC)-derived liver organoids (LO) sit between the cell line and the patient. They are human and multicellular, they contain hepatocyte-like, cholangiocyte-like, endothelial and mesenchymal populations ^27^, and, unlike patients, they allow infection dose, timing and viral isolate to be fixed experimentally. Progress with these systems has been rapid. hiPSC-derived hepatocyte-like cells support DENV infection and provide an alternative to transformed hepatic lines ^28^, and hPSC-derived LO have recently been used to model DENV-2 infection and to screen antivirals ^29^. In parallel, immune cells have been introduced into liver organoids: Kupffer cells derived from hiPSC erythro-myeloid progenitors (EMPs) have been integrated into LO to model septic liver dysfunction ^30^, and macrophage-augmented organoids built from primary human liver organoids model hepatitis E virus, SARS-CoV-2 and monkeypox virus infection ^31^. These two lines of work have not met. No human liver model containing resident macrophages has been used to study DENV and, more fundamentally, no system of any kind has compared infection in the presence and absence of resident macrophages while holding the rest of the tissue constant. Without such a comparison, no phenotype can be attributed to the macrophage compartment. Such a model is within reach, and Kupffer cells might also be derived from monocytes rather than from EMPs, potentially simplifying the protocol. Although fetal EMPs are their physiological precursors, circulating monocytes that enter the liver upon injury can also differentiate into Kupffer cells, with hepatic niche cells imprinting Kupffer cell identity upon them ^32–34^. Because monocytes are more readily obtained, they offer a convenient route to seeding resident-like macrophages into liver organoids.

Here, we establish a matched pair of hiPSC-derived liver organoids, LO and LO-Mac, that differ only in the presence of Kupffer-like macrophages (Mac), and we use it to define the contribution of liver-resident macrophages to DENV infection of human liver tissue. We show that hiPSC-derived monocytes differentiate further into Kupffer cells within the organoid, and that their addition leaves the hepatic compartment essentially unchanged in gene expression profile, organoid size, albumin secretion, urea production or CYP3A4 activity. Differences upon infection are therefore attributable to macrophages rather than to altered hepatic differentiation. Using single-cell RNA sequencing (scRNA-seq) of infected organoids, we find that DENV-2 infection resolves Kupffer-like cells into two contrasting states: an almost entirely infected cluster that drives the proinflammatory interferon response, and bystander cells with little detectable virus, which instead acquire an anti-inflammatory, regulatory program. Macrophages also increase infection of the hepatic compartment. Measuring infectious virus and secreted cytokines over time, we find that LO-Mac mount the strongest type I interferon and proinflammatory response and nonetheless sustain infectious virus for days beyond the point at which organoids lacking macrophages lose it. We extend this comparison to clinical isolates of all four serotypes, which differ in how long infectious virus is maintained: while DENV-1, DENV-2 and DENV-4 have a sustain infection, DENV-3 fails to sustain it and is cleared. Finally, we generate a replication-competent DENV-2/mScarlet reporter virus that converts the LO-Mac system into a live, quantitative and scalable platform for antiviral testing. Our findings establish an isogenic human liver model with resident macrophages, a platform that extends beyond viral infection to the study of liver physiology and Kupffer cell function in a range of conditions. Applied to DENV, this model reveals that liver-resident macrophages sustain, rather than restrict, DENV infection of human liver tissue, and that infection resolves Kupffer-like cells into contrasting proinflammatory and anti-inflammatory, regulatory states.

## Results

### hiPSC-derived progenitors, but not hiPSCs, are susceptible to DENV-2

To model DENV infection of the human liver, we generated the cellular components of a vascularized liver organoid (LO) from a single reference line, WT-11 hiPSCs (Figure 1A), and validated each differentiation by lineage-defining markers (Figure 1B–1H; Videos S1–S4). Hepatic endoderm (HE) was derived through endoderm induction, whereas septum transversum mesenchyme (STM) and endothelial cells (EC) were derived through mesoderm induction. HE and STM were generated as described ^27^, and EC with the STEMdiff Endothelial differentiation kit. HE, induced with Activin A and WNT3a followed by BMP4 and FGF2, acquired nuclear HNF4α, the master regulator of hepatic differentiation and liver morphogenesis, which was absent in hiPSCs (Figure 1B) ^35^. STM, generated by sequential BMP4/CHIR, BMP4/FGF and FGF/PDGF-BB treatment, expressed the mesenchymal markers LHX2 and WT1, together with myosin IIA, which drives the self-condensation required for liver-bud formation (Figure 1C; Figure S1A and S1B) ^36^. EC, obtained by mesoderm induction followed by EC induction, were CD31⁺CD144⁺, rising from 35% at 7 days post differentiation (dpd) to >90% at 14 dpd, with junctional CD31 and CD144 staining (Figures 1D and 1E).

**Figure 1.**
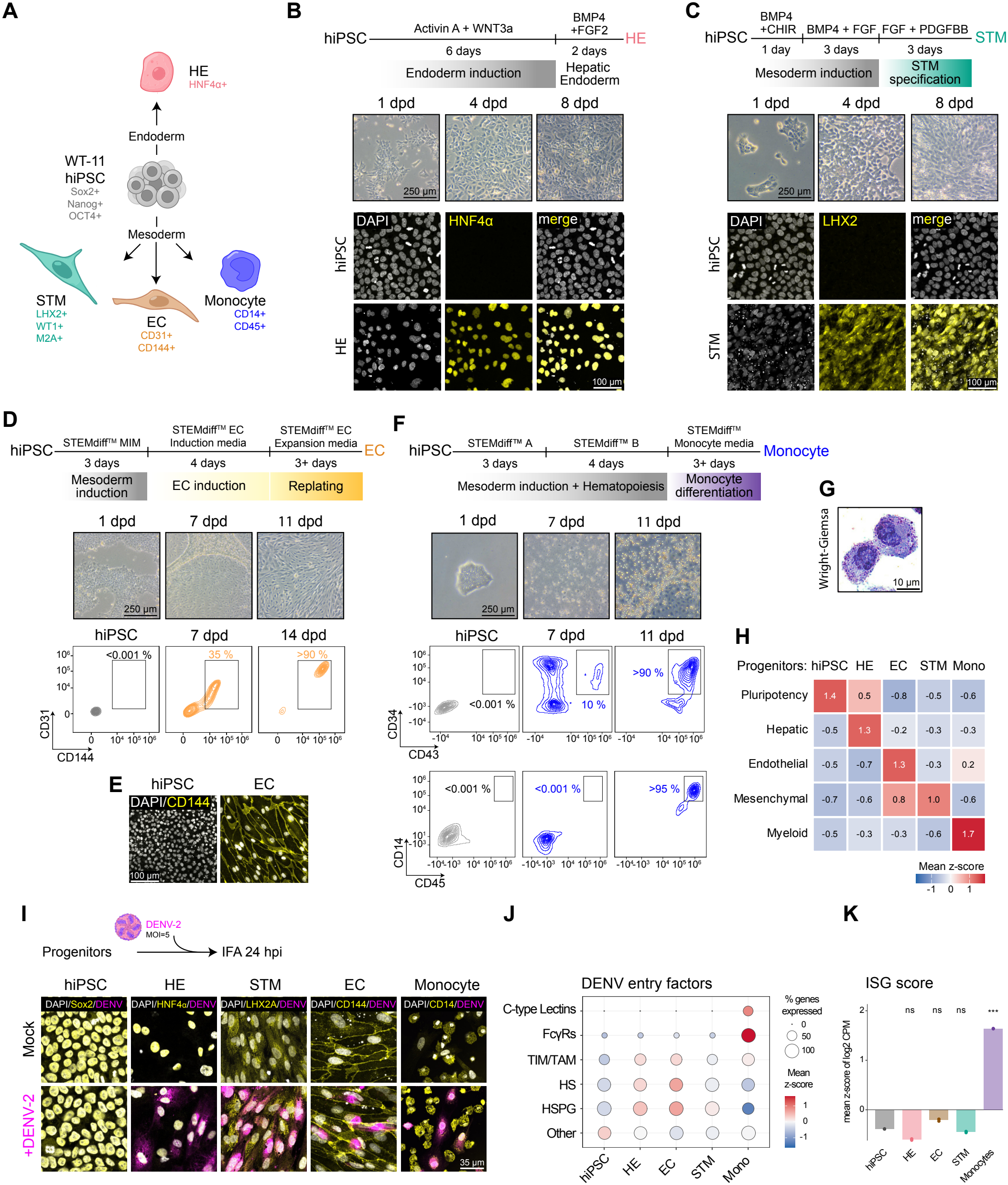
Differentiation and characterization of hiPSC-derived progenitors and their permissiveness to DENV-2. **(A)** Schematic of the differentiation strategy. WT-11 hiPSCs (SOX2^+^, NANOG^+^, OCT4^+^) were differentiated through definitive endoderm toward hepatic endoderm (HE; HNF4α^+^) and through mesoderm toward endothelial cells (EC; CD31^+^, CD144^+^), septum transversum mesenchyme (STM; LHX2^+^, WT1^+^, M2A^+^) and monocytes (CD14^+^, CD45^+^). **(B)** HE differentiation. Top: timeline of endoderm induction (Activin A + WNT3a, 6 days) followed by hepatic endoderm specification (BMP4 + FGF2, 2 days). Middle: representative brightfield images at 1, 4 and 8 days post differentiation (dpd); scale bar, 250 µm. Bottom: immunofluorescence for DAPI (grey) and HNF4α (yellow) in hiPSC and HE; scale bar, 100 µm. **(C)** STM differentiation. Top: timeline of mesoderm induction (BMP4 + CHIR, 1 day) followed by STM specification (BMP4 + FGF, 3 days; then FGF + PDGFBB, 3 days). Middle: brightfield at 1, 4 and 8 dpd; scale bar, 250 µm. Bottom: immunofluorescence for DAPI and LHX2 in hiPSC and STM; scale bar, 100 µm. **(D)** EC differentiation. Top: timeline (STEMdiff mesoderm induction, 3 days; EC Induction Medium, 4 days; EC Expansion Medium with replating, 3+ days). Middle: brightfield at 1, 7 and 11 dpd; scale bar, 250 µm. Bottom: flow cytometry for CD31 vs CD144 in hiPSC and at 7 and 14 dpd (CD31^+^CD144^+^ cells rising from <0.001% in hiPSC to 35% at 7 dpd and >90% at 14 dpd). **(E)** Immunofluorescence for DAPI and CD144 in hiPSC and EC; scale bar, 100 µm. **(F)** Monocyte differentiation. Top: timeline (STEMdiff Hematopoietic differentiation media A, 3 days and media B, 4 days; Monocyte Differentiation Medium, 3+ days). Middle: brightfield at 1, 7 and 11 dpd; scale bar, 250 µm. Bottom: flow cytometry for CD34 vs CD43 and CD14 vs CD45 across differentiation (CD34^+^CD43^+^ cells rising to >90% and CD14^+^CD45^+^ monocytes to >95% by 11 dpd). **(G)** Wright–Giemsa staining of hiPSC-derived monocytes; scale bar, 10 µm. **(H)** Heatmap of mean z-scores for lineage signature scores (pluripotency, hepatic, endothelial, mesenchymal, myeloid) across hiPSC, HE, EC, STM and monocyte (Mono) populations. **(I)** Progenitors were infected with DENV-2 (strain 16681 infectious clone, GenBank U87411.1) at MOI = 5 and analyzed by immunofluorescence at 24 hpi. Mock (top) and DENV-2–infected (bottom) cells stained for DAPI, the lineage marker indicated above each column (SOX2, HNF4α, LHX2, CD144, CD14; yellow) and DENV antigen (magenta); scale bar, 35 µm. **(J)** Dot plot of DENV entry-factor gene categories (C-type lectins, FcγRs, TIM/TAM, heparan sulfate [HS], HSPG, other) across cell types. Dot size, percent of genes expressed; colour, mean z-score. **(K)** Interferon-stimulated gene (ISG) score (mean z-score of log_2_(CPM + 1) across all detected ISGs) per RNA-seq library, by cell type (n = 3 biological replicates per group). Each progenitor was compared with hiPSC by a CAMERA competitive gene-set test (limma-voom) with Benjamini–Hochberg correction; ns, not significant; ***FDR < 0.001. Only monocytes differed significantly from hiPSC (FDR ≈ 1.1 × 10^−1^^8^; HE, EC and STM, ns).

To incorporate liver-resident macrophages, we took advantage of the capacity of monocytes to acquire a Kupffer-cell identity under hepatic niche cues ^32,33^. Rather than the EMP-derived route reported previously ^30^, we generated hiPSC-derived monocytes to be combined with the HE, STM and EC progenitors described above so that their niche signals would drive monocyte differentiation into Kupffer-like cells. Monocytes were generated with STEMdiff monocyte differentiation kits: mesoderm induction combined with hematopoietic specification (Figure 1F, top) produced CD34⁺ progenitors with emerging CD43 at 7 dpd, maturing to >90% CD34⁺CD43⁺ and >95% CD14⁺CD45⁺ by 11 dpd (Figure 1F, bottom). These cells showed typical monocyte morphology by Wright–Giemsa staining, with indented, U-shaped nuclei and cytoplasmic azurophilic granules (Figure 1G).

Bulk RNA-seq confirmed progenitor identity: replicates were highly reproducible (Spearman r = 0.97–1.00) and separated by cell type on PCA (Figure S1C). All progenitors silenced the pluripotency genes OCT4, NANOG and SOX2 and induced their respective lineage programs (Figure S1D): HNF4A, FOXA1/2/3 and AFP in HE; WT1 and LHX2 in STM; PECAM1 and CDH5 in EC; and CD14, PTPRC and SPN in monocytes; with each population scoring highest for its own program (Figure 1H).

To determine whether these progenitors support DENV-2 infection, we infected hiPSCs and each progenitor population with DENV-2 (strain 16681 infectious clone, GenBank U87411.1) at a multiplicity of infection (MOI) of 5. At 24 hours post infection (hpi) HE, STM, EC and monocytes were all DENV-2 antigen-positive, whereas hiPSC showed no signs of infection (Figure 1I), consistent with the differentiation-dependent susceptibility reported for flaviviruses, in which stem cells are refractory ^37,38^. To understand this refractoriness, we asked whether hiPSCs lack DENV entry factors or instead mount a stronger basal antiviral response than the susceptible progenitors. Examining entry factors and cofactors curated from recent reviews ^39–41^, hiPSCs lacked transcripts for the C-type lectins (CD209, CLEC4M, MRC1, CLEC5A), the TIM/CD300A and Fcγ receptors, retaining only the ubiquitous heparan sulfate, GRP78 and RPSA machinery, whereas each progenitor expressed its own candidate receptors (HE: HAVCR1/TIM-1 and TYRO3; STM and EC: elevated AXL; EC: highest αV/β3 integrin; monocytes: MRC1, CLEC5A and Fcγ receptors) (Figure 1J; Figure S1E). The basal antiviral state, by contrast, did not track with susceptibility: using a curated list of antiviral interferon-stimulated genes (ISGs) ^42^, the overall ISG score of hiPSCs was no higher than that of HE, EC or STM (Figure 1K; Figure S1F; camera FDR 0.14–0.69), and monocytes, which were readily infected, showed the highest ISG expression (FDR < 10⁻¹⁷). Thus, hiPSC refractoriness to DENV-2 is better explained by the absence of lineage-specific entry factors than by a higher basal antiviral state. Together, these four hiPSC-derived progenitor populations display their expected lineage markers and are each susceptible to DENV-2 infection, providing the cellular building blocks for our liver organoid system.

### hiPSC-derived monocytes acquire a Kupffer-like identity within liver organoids

To test whether monocytes differentiate into Kupffer-like macrophages within an assembled organoid, we aggregated the hepatic progenitors in ultra-low-attachment ELPLASIA plates under two conditions: HE, EC and STM alone to form liver organoids (LO), and the same progenitors together with monocytes (HE:EC:STM:Monocytes, 5:1:1:1 ratio) to form macrophage-containing organoids (LO-Mac) (Figure 2A). Both were cultured for 14 days post co-culture (dpc) with macrophage colony-stimulating factor (M-CSF) (Figure 2B), which promotes macrophage differentiation and Kupffer-cell generation in this system ^30^.

**Figure 2.**
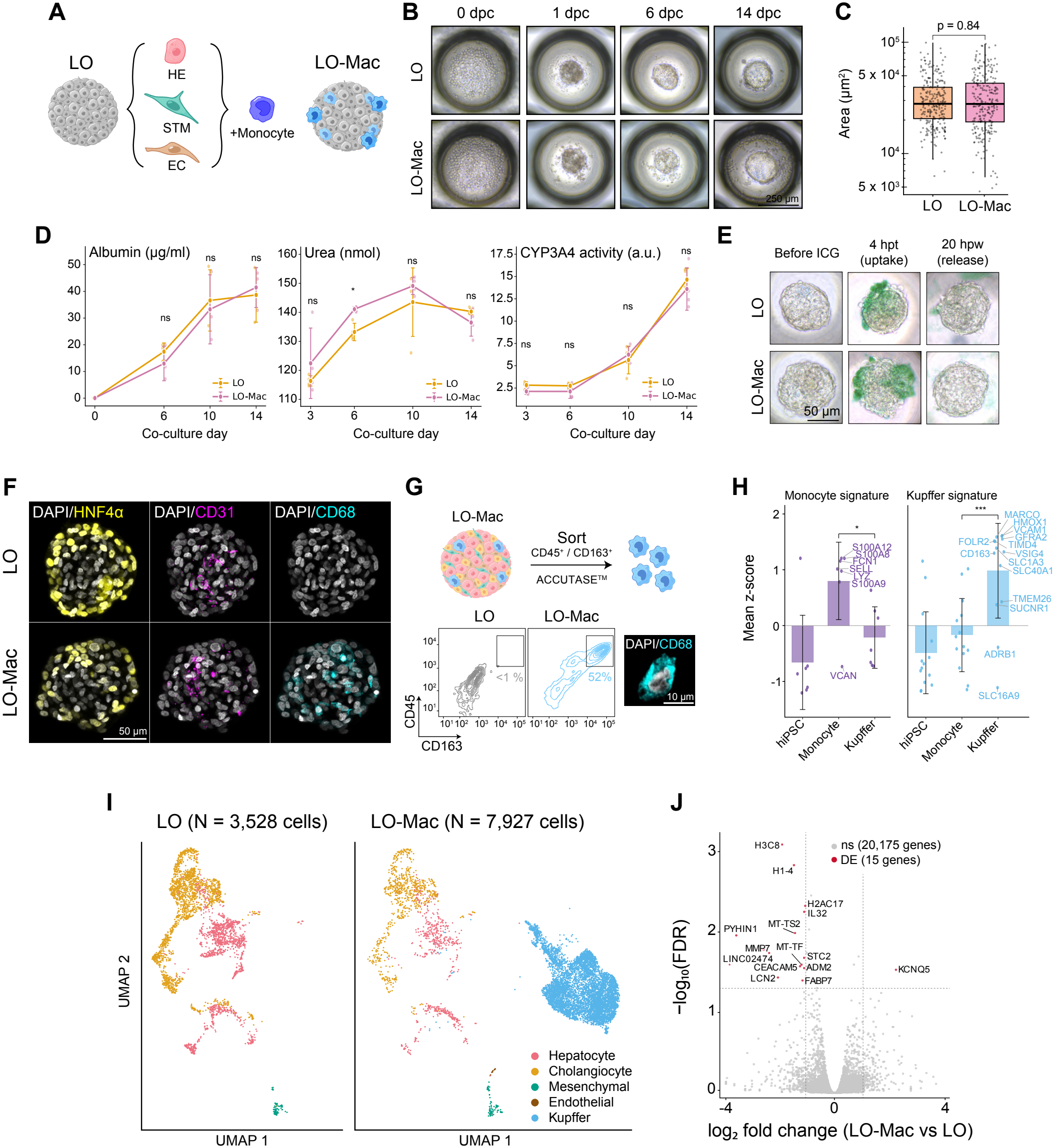
Assembly of isogenic liver organoids with and without Kupffer-like macrophages (LO and LO-Mac). **(A)** Schematic of organoid assembly. Liver organoids (LO) were formed from hepatic endoderm (HE), septum transversum mesenchyme (STM) and endothelial (EC) progenitors; macrophage-containing organoids (LO-Mac) from the same progenitors plus hiPSC-derived monocytes (HE:EC:STM:monocytes, 5:1:1:1). **(B)** Representative brightfield images of LO and LO-Mac at 0, 1, 6 and 14 days post co-culture (dpc); scale bar, 250 µm. **(C)** Cross-sectional area (µm^2^) of LO and LO-Mac organoids (box plots; each point, one organoid). p = 0.84, Mann–Whitney U (Wilcoxon rank-sum) test. **(D)** Albumin secretion (µg/ml), urea production (nmol) and CYP3A4 activity (a.u.) of LO and LO-Mac over co-culture time (mean ± SD; n = 3 biological replicates for albumin, n = 4 for urea and CYP3A4). LO and LO-Mac were compared at each time point by Welch’s t-test with Šidák correction; ns, not significant; *p ≤ 0.05. **(E)** Indocyanine green (ICG) uptake and release by LO and LO-Mac: before ICG, 4 h post ICG treatment (uptake, 4 hpt) and 20 h post washout (release, 20 hpw); scale bar, 50 µm. **(F)** Immunofluorescence of LO and LO-Mac for DAPI (grey) with HNF4α (yellow), CD31 (magenta) and CD68 (cyan); scale bar, 50 µm. **(G)** Isolation of Kupffer-like cells. LO-Mac were dissociated with Accutase and CD45^+^CD163^+^ cells sorted by flow cytometry (representative CD45 vs CD163 plots; CD45^+^CD163^+^ cells, 52% of LO-Mac and <1% of LO). Inset: immunofluorescence of sorted cells for DAPI and CD68; scale bar, 10 µm. **(H)** Bulk RNA-seq of sorted cells: mean z-score of the monocyte-identity signature (left) and the human Kupffer-cell signature (right) in hiPSC, hiPSC-derived monocytes and sorted Kupffer-like cells (bars, mean ± SD; points, individual signature genes). Kupffer-like cells were compared with monocytes by limma camera/fry with Benjamini–Hochberg correction; *p < 0.05, ***p < 0.001. **(I)** UMAP of scRNA-seq profiles of LO (N = 3,528 cells) and LO-Mac (N = 7,927 cells), coloured by population (hepatocyte, cholangiocyte, mesenchymal, endothelial, Kupffer). **(J)** Volcano plot of differential expression between LO-Mac and LO in HE-derived cells (pseudobulk edgeR quasi-likelihood F-test). Genes with FDR < 0.05 and |log_2_ fold change| > 1 were called differentially expressed (red; 15 genes); all other tested genes are shown in grey (20,175 genes).

Because immune cells could in principle alter hepatic differentiation, and because organoids derived from embryonic-like progenitors are often functionally immature, we compared the size and function of LO and LO-Mac. Organoid size was similar (Figure 2C; p = 0.84, Mann–Whitney U test). To assess hepatic maturation we measured albumin secretion, which reflects the synthetic function of hepatocytes, urea production, which reflects nitrogen metabolism, and CYP3A4 activity, the main drug-metabolizing enzyme of the adult liver, which is low in fetal-like hepatocytes ^43^. Albumin secretion and CYP3A4 activity increased over time and were highest at 14 dpc, and urea production increased until 10 dpc, indicating progressive functional maturation (Figure 2D). These readouts did not differ between LO and LO-Mac at most time points; the exception was a small increase in urea in LO-Mac at 6 dpc (Figure 2D). Both organoid types also took up indocyanine green (ICG) and released it after washout (Figure 2E), a process that depends on hepatocyte uptake transporters and biliary excretion ^44^.

We then asked whether the added monocytes persisted and adopted a macrophage phenotype. Immunostaining for CD68, a lysosomal glycoprotein expressed across the mononuclear phagocyte lineage, detected CD68⁺ cells only in LO-Mac, whereas HNF4α⁺ hepatic cells and CD31⁺ EC were present in both organoid types (Figure 2F). To characterize these cells, we dissociated LO-Mac and sorted CD45⁺CD163⁺ cells, using CD163, a scavenger receptor expressed at low levels on monocytes and enriched on tissue-resident macrophages, including Kupffer cells ^34^. CD45^+^CD163^+^ cells represented 52% of all dissociated cells and were CD68^+^ (Figure 2G). Because CD68 and CD163 are shared across the monocyte/macrophage lineage and do not by themselves distinguish monocytes from tissue-resident macrophages, we used transcriptomics to establish identity: RNA-seq of the sorted cells showed that they had downregulated monocyte identity genes, and upregulated the human Kupffer-cell signature, including *VSIG4*, *CD163*, *MARCO*, *TIMD4* and *FOLR2* (Figure 2H; Figure S2A).

Finally, we used scRNA-seq to resolve the cellular composition of LO and LO-Mac (Figure 2I). Marker genes identified hepatocyte-like, cholangiocyte-like, mesenchymal and Kupffer-like populations (Figure S2B). HE-derived cells formed both hepatocyte-like and cholangiocyte-like populations in similar proportions in the two organoid types (hepatocyte-like cells 40–41% of HE-derived cells in LO and 41–44% in LO-Mac; Figure S2C), and a Kupffer-like cluster appeared only in LO-Mac. Mesenchymal and EC were rare in the scRNA-seq, although CD31⁺ cells were present in both organoid types by immunostaining (Figure 2F). Because HE-derived cells were the majority of the input and the organoids were difficult to dissociate, these populations are likely under-represented, and we therefore do not interpret the proportions as the true organoid composition. Importantly, adding macrophages barely altered the HE-derived cells: only 15 of 20,190 genes differed between LO-Mac and LO, and hepatocyte function and maturation genes were unchanged (Figure 2J), consistent with the functional data (Figure 2D). Entry factors and basal ISG expression were distributed in a cell-type-specific way in the uninfected organoids (Figures S2D and S2E): the lectin and Fcγ-receptor routes were restricted to Kupffer-like cells, whereas HE-derived cells expressed *HAVCR1* and *TYRO3*, so each population has a distinct route for DENV entry. Together, these results indicate that hiPSC-derived monocytes lose their monocyte identity and acquire a Kupffer-like signature within the liver organoid, and that LO and LO-Mac constitute a matched pair differing essentially only in the presence of this compartment.

### Kupffer-like macrophages mount opposing responses to DENV-2: proinflammatory activation in infected cells and an anti-inflammatory program in bystanders

To determine how liver organoids respond to DENV-2 and whether Kupffer-like cells change that response, we infected LO and LO-Mac with the DENV-2 16681 infectious clone at a MOI of 5 (Figure 3A). At 24 hpi, immunofluorescence detected DENV-2 antigen in HNF4α⁺ hepatic cells in both organoid types and in CD68⁺ macrophages in LO-Mac (Figure 3B), establishing that both systems, and the Kupffer-like compartment itself, are susceptible to infection. We then profiled both cultures by scRNA-seq (Figure 3C).

**Figure 3.**
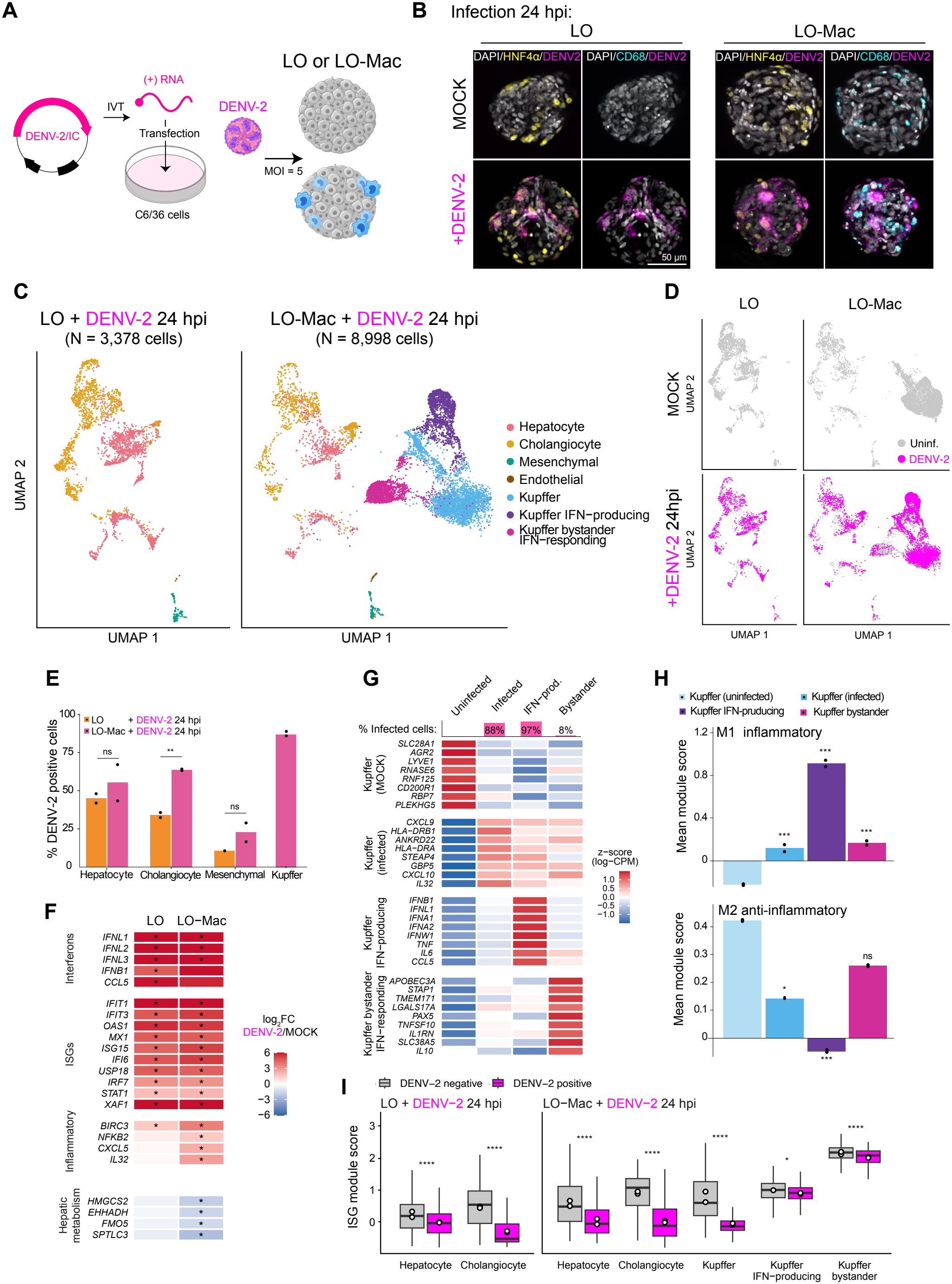
DENV-2 infection of LO and LO-Mac and the single-cell response of the hepatic and Kupffer-like compartments. **(A)** Schematic of reporter-free DENV-2 production and infection. The DENV-2 16681 infectious clone (IC) was in vitro transcribed (IVT) to (+)-strand RNA, transfected into C6/36 cells to generate DENV-2, which was used to infect LO or LO-Mac at MOI = 5. **(B)** Immunofluorescence of LO and LO-Mac at 24 hpi, mock-infected or DENV-2–infected, stained for DAPI (grey) with HNF4α (yellow) or CD68 (cyan) and DENV-2 antigen (magenta); scale bar, 50 µm. **(C)** UMAP of scRNA-seq profiles of LO + DENV-2 (N = 3,378 cells) and LO-Mac + DENV-2 (N = 8,998 cells) at 24 hpi, coloured by population (hepatocyte, cholangiocyte, mesenchymal, endothelial, Kupffer, Kupffer IFN-producing, Kupffer bystander IFN-responding). **(D)** The same UMAPs coloured by DENV-2 status (uninfected, grey; DENV-2–positive, magenta) for mock- and DENV-2–infected LO and LO-Mac at 24 hpi. **(E)** Percentage of DENV-2–positive cells per population in LO and LO-Mac at 24 hpi (points, n = 2 replicate cultures). Conditions were compared by a quasibinomial generalized linear model on the positive/negative cell counts per replicate; ns, not significant; **p < 0.01 (cholangiocyte-like cells, 34% to 64%, p = 0.005). **(F)** Heatmap of log_2_ fold change (DENV-2/mock) for interferon, interferon-stimulated gene (ISG), inflammatory and hepatic-metabolism genes in hepatic cells of LO and LO-Mac (edgeR; dots mark FDR < 0.05). **(G)** Heatmap of gene expression (z-score of log_2_ CPM) across Kupffer-like states (uninfected/mock, infected, IFN-producing and bystander IFN-responding), with the percentage of DENV-2–infected cells per state indicated above each column. **(H)** M1-inflammatory (top) and M2 anti-inflammatory (bottom) module scores across Kupffer-like states (uninfected, infected, IFN-producing, bystander; mean ± SD, points are replicates). Module scores were tested at the pseudobulk level by limma camera; ns, not significant; *p < 0.05, ***p < 0.001. **(I)** ISG module score of DENV-2–negative versus DENV-2–positive cells per population in LO and LO-Mac at 24 hpi (box plots). Negative and positive cells were compared within each population by the Wilcoxon rank-sum test with Benjamini–Hochberg correction; *p < 0.05, ****p < 0.0001.

Although the DENV-2 genome lacks a poly(A) tail, 10x Genomics 3′ chemistry captured viral RNA, which marked the infected cells (Figure 3D). After cell filtering, ∼8.8 million viral unique molecular identifiers (UMIs) were detected in DENV-2-positive cells, representing ∼3.5% (LO) and ∼4.2% (LO-Mac) of all UMIs, compared with 0–3 per million in uninfected cultures (Figures S3A and S3B). Viral reads covered the whole genome and mapped close to endogenous A runs of ≥4 nt (Figure S3A), suggesting that these A-rich stretches are captured by the oligo-dT primers. Consistent with this, coverage was enriched ∼200–250 nt upstream of the A runs (Spearman ρ = 0.32, permutation p = 0.026; Figure S3C), as expected for reads primed internally. Viral reads have been detected by scRNA-seq in infected cells before ^29,45,46^; the A-run analysis suggests a mechanism for how they are captured.

DENV-2 infected 39% of cells in LO and 66% in LO-Mac. The presence of macrophages increased infection of cholangiocyte-like cells, from 34% to 64% (p = 0.005, quasibinomial generalized linear model on positive and negative cell counts per replicate), with a similar but non-significant trend in hepatocyte-like and mesenchymal cells (Figure 3E). Infected hepatic cells induced type III interferons and ISGs in both cultures and lost hepatic metabolism genes (Figure 3F).

Kupffer cells maintain a tolerogenic, anti-inflammatory and tissue-protective program at steady state, often described as M2-like, which limits inflammation against gut-derived antigens ^24,25^. We therefore asked how DENV-2 infection affects this program. Infection resolved the Kupffer-like compartment into three states that differed markedly in their degree of infection and their response to it (Figure 3G). Two were composed almost entirely of infected (DENV⁺) cells but responded in opposite ways: a non-responding state (88% DENV⁺) that mounted no detectable cytokine response, and an interferon (IFN)-producing state (97% DENV⁺) expressing type I and type III interferons, TNF, IL6 and CCL5; within this state, infected cells additionally gained an antigen-presentation program (CXCL9, HLA-DRB1). The third was a bystander state that remained largely uninfected (<8% DENV⁺). Kupffer-like cells from uninfected organoids displayed the expected resting, M2-like program. Bystander cells shared this M2-like backbone but did not simply remain in the resting state: despite being largely uninfected, they additionally induced an ISG response together with the regulatory genes IL10 and IL1RN, defining a distinct, actively anti-inflammatory profile absent from Kupffer-like cells in uninfected organoids (Figure 3G). Scoring the states against M1 and M2 signatures, infection increased M1-inflammatory scores in all three states, most strongly in IFN-producing cells (∼0.9 versus ∼0.1–0.2), which also lost the M2 program, whereas bystanders retained M2 polarization alongside this induced regulatory signature (Figure 3H; Figure S3D).

Finally, DENV-2-positive hepatic and Kupffer-like cells had lower ISG scores than DENV-2-negative cells from the same culture, although still above uninfected cultures (Figure 3I), consistent with DENV-2 antagonism of interferon signaling such as NS5-mediated STAT2 degradation ^12^. Together, these results indicate that DENV-2 infects Kupffer-like macrophages and partitions them into two functionally distinct states, an infected, interferon-producing state and an interferon-responding bystander state. Their presence increases infection of the hepatic compartment, an outcome that a single-cell-type culture could not reveal.

### Kupffer-like macrophages sustain infectious DENV-2 despite a stronger antiviral response

The scRNA-seq above captured a single time point, so we next asked how infection and the cytokine response evolve over time. To follow the production of infectious virus, we measured titers by plaque assay in the supernatants of LO and LO-Mac up to 96 hpi (Figure 4A, left). We first infected at a high MOI of 5 to infect essentially all cells synchronously and follow a single round of replication (one-step growth curve). Titers were similar in both cultures up to 24 hpi (∼10⁵–10⁶ PFU/mL) but diverged afterwards: in LO, titers fell to the detection limit by 72–96 hpi, whereas LO-Mac maintained ∼10⁵ PFU/mL through 96 hpi. We also followed infection at a low MOI of 0.2 (multi-step growth curve), where only a fraction of cells is infected initially and the virus must spread and amplify through successive rounds, more closely reflecting the propagation of infection across a tissue. The same divergence started earlier, at 48 hpi (Figure 4A, right). Despite the loss of infectious virus in the supernatant of LO, DENV-2 antigen was still detected at 96 hpi, although not in HNF4α⁺ hepatic cells, which were no longer detected in these organoids; in LO-Mac, DENV-2 antigen was detected in both HNF4α⁺ and CD68⁺ cells (Figure 4B).

**Figure 4.**
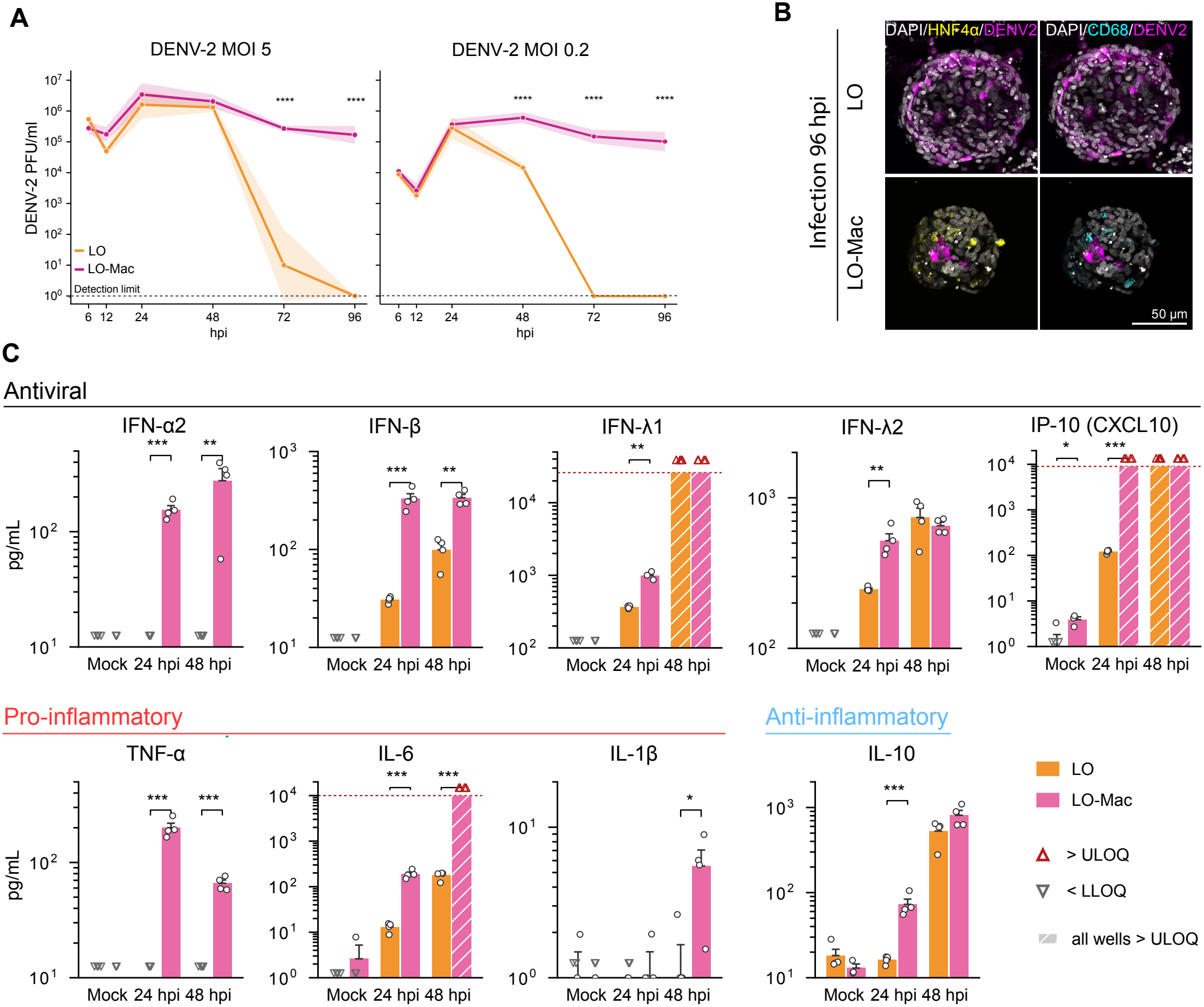
Kupffer-like macrophages sustain infectious DENV-2 despite a stronger interferon and inflammatory response. **(A)** DENV-2 titers (PFU/mL, log_10_ scale) in the supernatants of LO and LO-Mac over 6–96 hpi, after infection at MOI 5 (one-step growth, left) and MOI 0.2 (multi-step growth, right). Geometric mean ± SD, n = 4 biological replicates; dashed line, detection limit. LO-Mac were compared with LO at each time point by two-way ANOVA on log_10_(PFU/mL) (condition × time) with per-time-point contrasts and Šídák correction; ****p < 0.0001. **(B)** Immunofluorescence of LO and LO-Mac at 96 hpi, stained for DAPI (grey) with HNF4α (yellow) or CD68 (cyan) and DENV-2 antigen (magenta); scale bar, 50 µm. **(C)** Secreted cytokines measured by multiplex bead assay (LEGENDplex) in the supernatants of mock- and DENV-2–infected (24 and 48 hpi) LO and LO-Mac, grouped as antiviral (IFN-α2, IFN-β, IFN-λ1, IFN-λ2, IP-10/CXCL10), pro-inflammatory (TNF-α, IL-6, IL-1β) and anti-inflammatory (IL-10); concentration in pg/mL on a log scale (mean ± SD; n = 4 wells per condition, n = 3 for mock LO-Mac). Red triangle, value above the upper limit of quantification (ULOQ); grey triangle, below the lower limit of quantification (LLOQ); hatched bars, all wells above the ULOQ (not compared). LO and LO-Mac were compared at each time point by Welch’s t-test on log_10_(pg/mL + 1) with Benjamini–Hochberg correction; *p < 0.05, **p < 0.01, ***p < 0.001.

To test whether a weaker antiviral response in LO-Mac could account for the sustained titers, we quantified secreted cytokines at 24 and 48 hpi (Figure 4C). The opposite was true. At 24 hpi, LO-Mac secreted more type I interferons (IFN-α2, ∼155 pg/mL, undetectable in LO; IFN-β, ∼330 versus ∼31 pg/mL), more IFN-λ1 and IFN-λ2, more IP-10 (CXCL10), and more proinflammatory cytokines (TNF-α, ∼200 pg/mL, undetectable in LO; IL-6, ∼190 versus ∼13 pg/mL). IFN-α2, IFN-β, TNF-α and IL-6 were therefore largely dependent on the presence of macrophages, consistent with the IFN-producing Kupffer-like cells identified by scRNA-seq (Figure 3G), whereas IFN-λ was also produced by LO, consistent with the type III interferon response of infected hepatic cells (Figure 3F). At 48 hpi, IFN-α2, IFN-β and TNF-α remained higher in LO-Mac, and IL-1β rose modestly only in LO-Mac. IFN-λ1, IP-10 and IL-6 exceeded the upper limit of quantification in at least one culture at this time point and could not be compared. The anti-inflammatory cytokine IL-10 was also higher in LO-Mac at 24 hpi (∼73 versus ∼16 pg/mL) and then increased in both cultures, reaching similar levels at 48 hpi (Figure 4C).

Together, these results indicate that the maintenance of infectious DENV-2 in LO-Mac is not explained by a weaker interferon or inflammatory response, which would be expected to restrict viral replication and eliminate infected cells, and that the presence of liver-resident macrophages sustains, rather than restricts, infectious virus in this system.

### DENV serotypes differ in the maintenance of infectious virus in liver organoids with Kupffer-like macrophages

To determine whether the maintenance of infectious virus in LO-Mac is specific to DENV-2 or extends to other serotypes, we used one clinical isolate of each serotype, derived from patient samples (Figure 5A): DENV-1 UIS272 (GenBank OR389009), DENV-2 BID-V594 (GenBank EU482725), DENV-3 BID-V1043 (GenBank EU482555) and DENV-4 PR06-65-740 whose genome we sequenced and assembled de novo in this study (GenBank PZ831218). Each belongs to a genotype that is widely represented among sequenced DENV genomes worldwide^47^. All four were amplified in C6/36 mosquito cells (Figure S5A) and infected and replicated in HuH-7 cells (Figure 5B), with serotype-specific kinetics in which DENV-1 reached the highest RNA levels (Figure 5C; p < 0.0001 at 24 hpi, one-way ANOVA on log₁₀(2−ΔCT) per time point with Šídák correction). At a MOI of 0.5, all four also infected LO-Mac at 24 hpi (Figure 5D).

**Figure 5.**
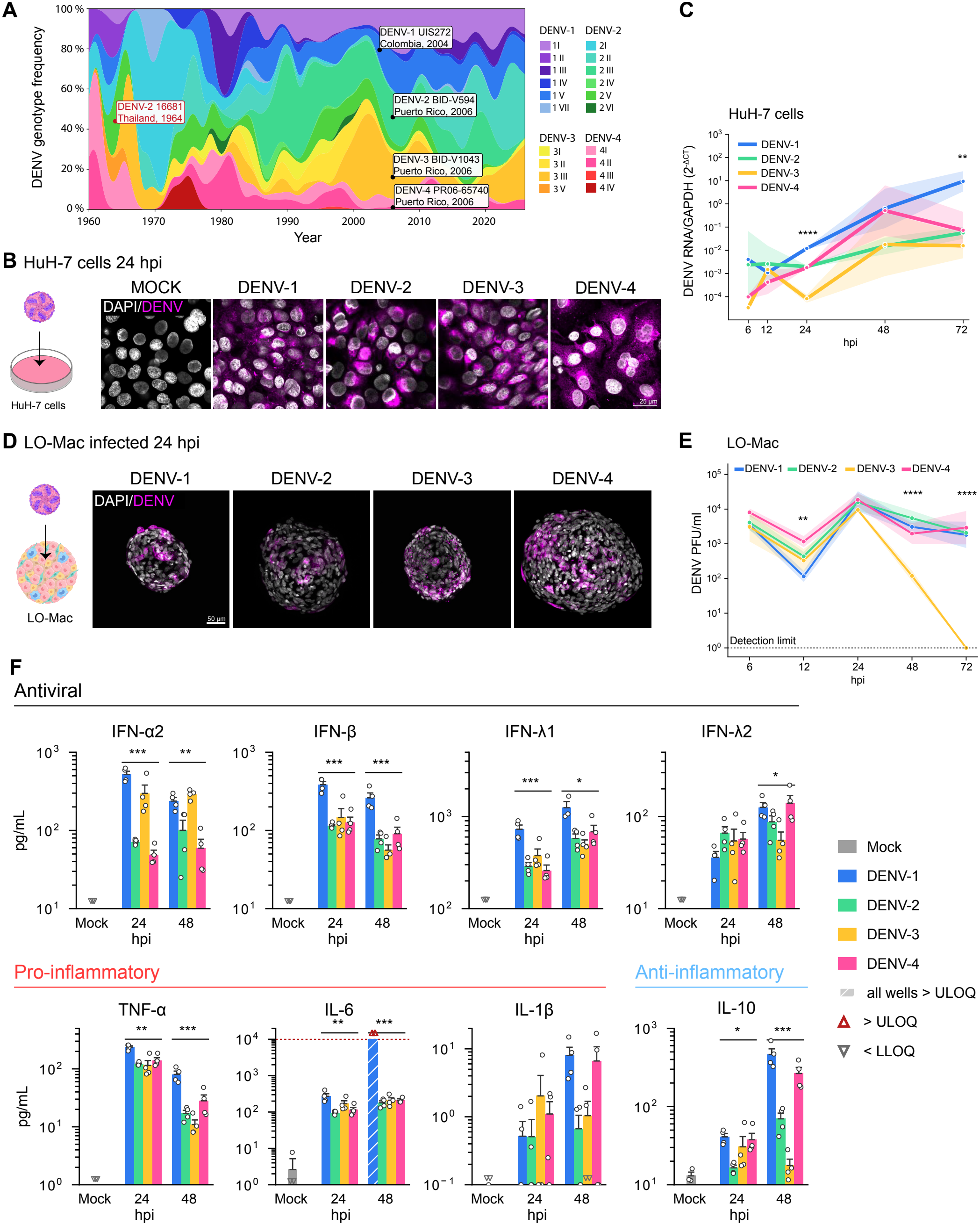
DENV serotypes differ in the maintenance of infectious virus in liver organoids with macrophages. **(A)** Global DENV genotype frequencies over time (stacked area, by serotype and genotype). The clinical isolates used here are highlighted: DENV-1 UIS272 (Colombia, 2004), DENV-2 BID-V594 (Puerto Rico, 2006), DENV-3 BID-V1043 (Puerto Rico, 2006) and DENV-4 PR06-65-740 (Puerto Rico, 2008), together with the DENV-2 16681 laboratory strain (Thailand, 1964) used in Figures 1–4. **(B)** Immunofluorescence of HuH-7 cells at 24 hpi, mock-infected or infected with each DENV serotype (DENV-1 to DENV-4), stained for DAPI (grey) and DENV antigen (magenta); scale bar, 25 µm. **(C)** DENV RNA relative to GAPDH (2^−ΔCT^) in HuH-7 cells over 6–72 hpi for the four serotypes (mean ± SD; n = 3 biological replicates). Serotypes were compared at each time point by one-way ANOVA on log_10_(2^−ΔCT^) with Šídák correction across time points; **p < 0.01, ****p < 0.0001. **(D)** Immunofluorescence of LO-Mac at 24 hpi infected with each DENV serotype (MOI 0.5), stained for DAPI (grey) and DENV antigen (magenta); scale bar, 50 µm. **(E)** DENV titers (PFU/mL, log_10_ scale) in LO-Mac supernatants over 6–72 hpi for the four serotypes (geometric mean ± SD; n = 4 biological replicates); dashed line, detection limit. Serotypes were compared at each time point by one-way ANOVA on log_10_(PFU/mL) with Šídák correction; **p < 0.01, ****p < 0.0001. **(F)** Secreted cytokines (LEGENDplex) in LO-Mac supernatants from mock- and serotype-infected organoids (24 and 48 hpi), grouped as antiviral (IFN-α2, IFN-β, IFN-λ1, IFN-λ2), pro-inflammatory (TNF-α, IL-6, IL-1β) and anti-inflammatory (IL-10); pg/mL on a log scale (mean ± SD; n = 4 wells per serotype at 24 and 48 hpi; 72 hpi, n = 1, shown but not tested). Red triangle, above the upper limit of quantification (ULOQ); grey triangle, below the lower limit of quantification (LLOQ); hatched bars, all wells above the ULOQ. Serotypes were compared at each time point by one-way ANOVA on log_10_(pg/mL + 1) with Šídák correction; *p < 0.05, **p < 0.01, ***p < 0.001.

Although infectious titers in LO-Mac were similar for the four serotypes at 24 hpi (∼10⁴ PFU/mL), they diverged sharply thereafter. DENV-1, DENV-2 and DENV-4 sustained 10³–10⁴ PFU/mL through 72 hpi, whereas DENV-3 collapsed, falling to ∼10² PFU/mL at 48 hpi and to the detection limit at 72 hpi (Figure 5E; p < 0.0001 at 48 and 72 hpi, one-way ANOVA on log₁₀(PFU/mL) per time point with Šídák correction). DENV-3 thus provides a natural within-system control for loss of maintenance, showing that the sustained infection seen with the other three serotypes is not a generic property of the model but a feature that a serotype can fail to support.

To test whether the strength of the antiviral response explains this difference, we quantified cytokines in the supernatants at 24 and 48 hpi (Figure 5F). All serotype infections induced interferons, TNF-α and IL-6, with different magnitudes. DENV-3 induced more IFN-α2 than DENV-2 and DENV-4 at 24 hpi (∼300 versus ∼71 and ∼49 pg/mL; p < 0.001 across serotypes, one-way ANOVA on log₁₀(pg/mL + 1) with Šídák correction) and nonetheless lost infectious virus, so the strength of the interferon response did not predict maintenance. IL-10 at 48 hpi was lowest with DENV-3 (∼18 pg/mL), compared with ∼460 pg/mL for DENV-1 and ∼265 pg/mL for DENV-4 (p < 0.001 across serotypes, one-way ANOVA on log₁₀(pg/mL + 1) with Šídák correction), although DENV-2 was also low at this time point (∼70 pg/mL). Together, these results indicate that DENV serotypes differ in how long infectious virus is maintained in LO-Mac, and that this difference is not accounted for by the magnitude of the interferon response.

### A DENV-2/mScarlet reporter virus enables live antiviral testing in liver organoids with macrophages

Having established that LO-Mac support and sustain DENV infection, we asked whether infection could be followed in real time and used as a quantitative readout for antiviral compounds. Most flavivirus reporter viruses rely on luciferases ^48–50^, which give a bulk, population-level signal and require substrate addition; they therefore cannot resolve where infection occurs or track the same organoid over time. A fluorescent reporter virus is better suited to a three-dimensional tissue, where infection spreads unevenly from cell to cell: it allows the same organoid to be imaged live and non-destructively at successive time points, resolving both where infection occurs and how it spreads. Fluorescent DENV reporters have been described ^51^, so we used our DENV-2 infectious clone to build a reporter virus carrying the mScarlet-I gene (Figure 6A). The reporter, flanked by foot-and-mouth disease virus (FMDV) 2A sequences that release it from the viral polyprotein, was inserted after the first 35 amino acids of the capsid (CΔ). This fragment provides the cis-acting RNA elements of the capsid-coding region required for genome cyclization and replication ^52–54^, and the full-length capsid is re-expressed downstream so that all viral proteins are produced.

**Figure 6.**
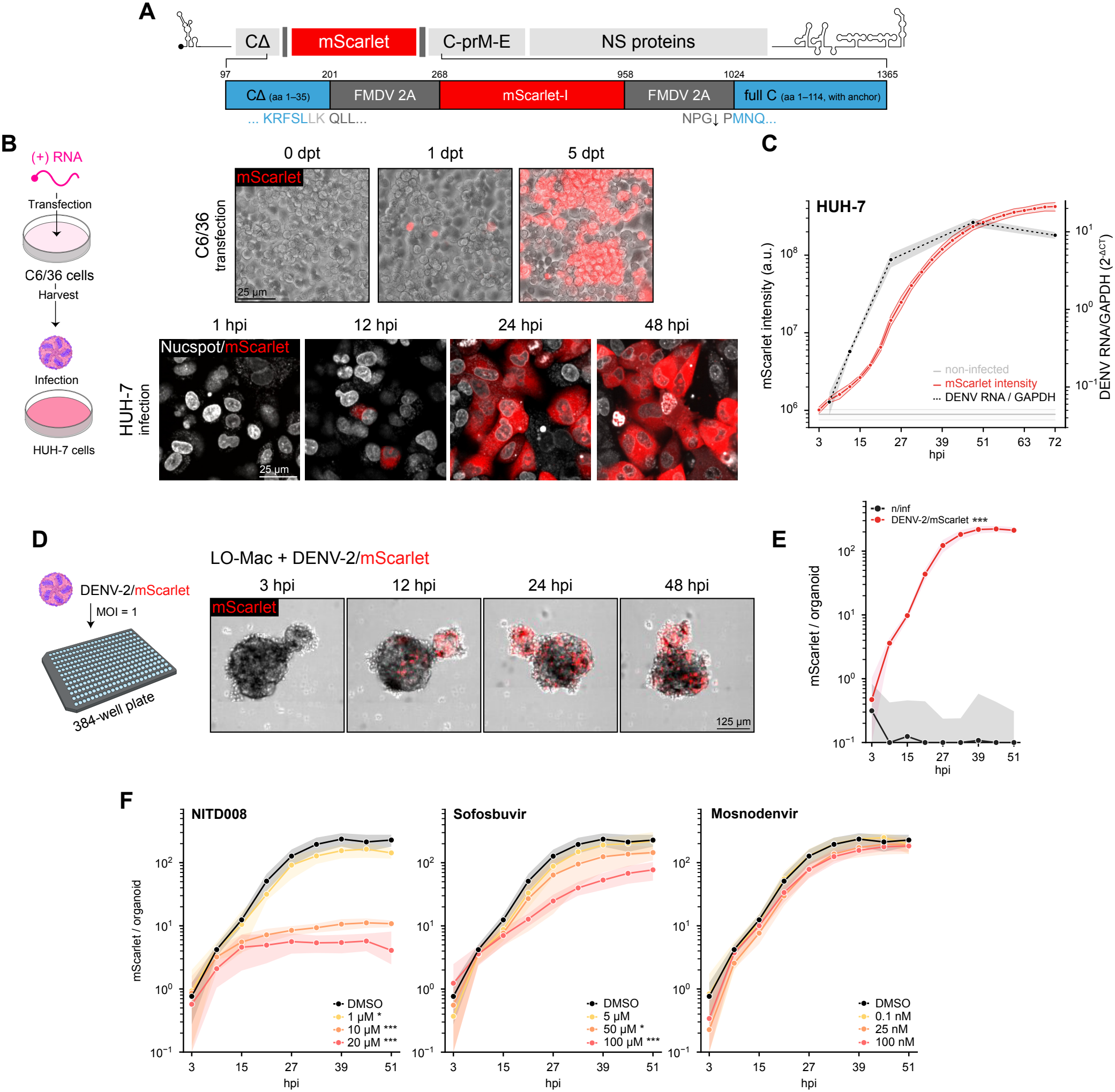
A DENV-2/mScarlet reporter virus enables live antiviral testing in liver organoids with macrophages. **(A)** Design of the DENV-2/mScarlet reporter genome. mScarlet-I was inserted after the first 35 codons of the capsid (CΔ, aa 1–35), flanked by foot-and-mouth disease virus (FMDV) 2A sequences, with the full-length capsid (aa 1–114, with anchor) re-expressed downstream so that all viral proteins are made; nucleotide positions and the 2A junction sequences are indicated. **(B)** Reporter production and infection. Left: schematic (in vitro transcription of the infectious clone, transfection into C6/36 cells, harvest and infection of HuH-7 cells). Top: mScarlet fluorescence in C6/36 cells at 0, 1 and 5 days post transfection (dpt); scale bar, 25 µm. Bottom: harvested DENV-2/mScarlet infecting HuH-7 cells (MOI = 1), NucSpot (grey) and mScarlet (red) at 1, 12, 24 and 48 hpi; scale bar, 25 µm. **(C)** mScarlet intensity (a.u., red) and DENV RNA relative to GAPDH (2^−ΔCT^, black) in HuH-7 cells over 3–72 hpi, with non-infected background (grey); mean ± SD, n = 6 wells. mScarlet followed the accumulation of viral RNA (Pearson r = 0.95, 6–72 hpi). **(D)** DENV-2/mScarlet infection of LO-Mac in ultra-low-attachment 384-well plates (MOI = 1): brightfield with mScarlet (red) at 3, 12, 24 and 48 hpi; scale bar, 125 µm. **(E)** mScarlet intensity per organoid area over 3–51 hpi in infected (red) versus non-infected (n/inf, black) LO-Mac (mean ± SD; n = 5 wells per condition). Infected and non-infected were compared by Welch’s t-test on the per-well area under the curve; ***p < 0.001. **(F)** Antiviral dose–response: mScarlet per organoid area over time in DENV-2/mScarlet–infected LO-Mac treated with NITD008, sofosbuvir or mosnodenvir at the indicated doses, or DMSO (mean ± SD; n = 5 wells). Each dose was compared with DMSO by Dunnett’s test on the per-well area under the curve; *p < 0.05, ***p < 0.001.

We produced the virus by *in vitro* transcription of the infectious clone and transfection of the RNA into C6/36 mosquito cells, where mScarlet was detected from 1 day post transfection (dpt) and in most cells by 5 dpt (Figure 6B). The harvested virus infected HuH-7 hepatic cells (MOI = 1), and the mScarlet signal accumulated at 12, 24 and 48 hpi (Figure 6B, Video S5). mScarlet intensity rose above the non-infected background and followed the accumulation of DENV RNA measured by RT-qPCR (Pearson r = 0.95 between 6 and 72 hpi; Figure 6C); at later times mScarlet remained high while viral RNA declined, as expected for a stable, accumulating fluorescent protein. Compared with the wild-type virus, the reporter showed a modest delay at early times (approximately 5–13 h in C6/36 and 1–5 h in HuH-7) and reached similar RNA levels from 48 hpi (Figure S6A).

To verify that the reporter tracks infection in organoids, we infected LO-Mac grown in ultra-low-attachment 384-well plates with DENV-2/mScarlet (MOI = 1) and imaged mScarlet at different hpi (Figure 6D, Video S6). Organoid area, measured with the vision model DINOv2 ^55^, did not differ between infected and non-infected organoids (Figure S6B), so we normalized total mScarlet intensity (Figure S6C) to organoid area (Figure 6E). Because total fluorescence scales with the amount of tissue, which varies between wells and changes over time independently of infection, this normalization allows kinetics and drug effects to be compared across wells. Infected LO-Mac showed a rapid increase in mScarlet per organoid area that plateaued at ∼40 hpi, whereas non-infected organoids remained at background (Figure 6E).

As a proof of concept that LO-Mac and the DENV-2/mScarlet reporter can be combined into an antiviral screening platform, we measured the activity of three compounds with known anti-DENV activity in the 384-well format (Figure 6F). The NS5 polymerase inhibitors NITD008 ^56^ and sofosbuvir ^57^ each reduced the mScarlet signal in a dose-dependent manner, by 96% at the highest dose of NITD008 tested (20 µM) and by 76% at the highest dose of sofosbuvir tested (100 µM), consistent with the lower potency of sofosbuvir against DENV. The effective concentrations were ∼10–20-fold higher than reported EC50 values in two-dimensional cell culture (NITD008 0.38–0.64 µM; sofosbuvir 1.4–4.9 µM), as expected in three-dimensional systems where drug exposure is limited by diffusion, matrix and protein binding, and drug activation. In contrast, the NS3–NS4B inhibitor mosnodenvir ^58^ did not significantly reduce the signal at the doses tested, the highest of which exceeded its reported EC50 by ∼1,600-fold (Figure S6D). Because DNA nuclear dyes such as NucSpot label cells with compromised membranes more strongly ^59^, we also used the NucSpot signal per organoid area as a readout of cytopathic effect in the same experiment: none of the antiviral doses increased it, whereas the positive control amiodarone did (Figure S6E).

Together, these results indicate that the DENV-2/mScarlet reporter allows live, quantitative measurement of infection and of antiviral activity in individual organoids. In combination with LO-Mac, it provides a human, multicellular and immunocompetent liver platform in a 384-well format, in which antiviral and immunomodulatory compounds can be screened against a tissue that supports both the hepatic and the resident-macrophage arms of the response to DENV infection. To our knowledge, this is the first replication-competent fluorescent flavivirus reporter virus applied in an organoid system, enabling longitudinal, spatially resolved imaging of infection in human tissue.

## Discussion

As the resident macrophages of the liver sinusoid, Kupffer cells are positioned to capture and clear bloodborne pathogens, and would be expected to limit viral infection of the liver. In primary Kupffer cells, for instance, DENV infection is abortive ^20^. Here, in a liver tissue context, we find the opposite: Kupffer cells sustain productive DENV infection.

Using a matched pair of hiPSC-derived liver organoids that differ only in the presence of Kupffer-like macrophages, we show that DENV-2 infects these macrophages and partitions them into two functionally distinct states: an interferon-producing inflammatory population, and interferon-responding bystanders that acquire a regulatory, anti-inflammatory profile (Figure 3). Macrophages also increase infection of the hepatic compartment, and infectious virus is maintained for days beyond the point at which organoids lacking macrophages lose it, despite a stronger interferon and inflammatory response (Figure 4). DENV serotypes differ in this maintenance (Figure 5), and a reporter virus converts the system into a live antiviral screening platform (Figure 6).

The central advantage of this model is that adding macrophages changes little else (Figure 2). The hepatic compartment of LO and LO-Mac was nearly indistinguishable, with 15 of 20,190 genes differing, no change in organoid size, and similar albumin secretion, urea production and CYP3A4 activity (Figure 2). Differences upon infection are therefore attributable mainly to macrophages rather than to altered hepatic differentiation. This control is difficult to achieve elsewhere. A recent hiPSC-derived liver organoid model supported DENV-2 replication and enabled antiviral screening ^29^, but it contained no resident macrophages and could therefore not address their contribution. In contrast, our design isolates this contribution directly.

Our macrophages arise from hiPSC-derived monocytes rather than from the erythro-myeloid progenitors (EMPs) used in the protocol we adapted ^30^. Within the organoid, monocytes lost their identity genes and acquired a Kupffer signature (*VSIG4*, *MARCO*, *TIMD4* and *FOLR2*). This is consistent with the capacity of the liver niche ^32–34^, and of hepatic cells *in vitro* ^60^, to impose Kupffer identity on monocytes. This route is relevant to human liver biology: monocyte-derived cells contribute to the Kupffer pool in the adult liver, especially during inflammation and injury, and can adopt a durable Kupffer-like phenotype, a process our system reproduces and that EMP-based protocols are not designed to model. Practically, it also offers a simpler route to macrophage-containing liver organoids, replacing the EMP-derived precursors of the original protocol with readily generated monocytes.

A second, methodological finding concerns how DENV can be followed by single-cell sequencing (Figure 3). Although the DENV genome lacks a poly(A) tail, 3′ scRNA-seq captured viral RNA at high abundance, accounting for ∼3.5% and ∼4.2% of all UMIs in infected LO and LO-Mac. Reads accumulated approximately 200–250 nucleotides upstream of internal A runs (Spearman ρ = 0.32, permutation p = 0.026), which suggests that oligo-dT primes on A-rich stretches of the viral genome. The effect is modest, and we present it as a likely route of capture rather than a demonstrated mechanism. Viral reads have been recovered by scRNA-seq before ^29,45,46^, but, to our knowledge, a mechanism for their capture in poly(A)-based protocols had not been proposed. Two practical consequences follow. Heavily infected cells often show a high fraction of mitochondrial transcripts, so a standard threshold removes them preferentially and biases comparisons between infected and uninfected populations; in our data, 522 DENV-2-positive cells would have been excluded. Calling infected cells also required a depth-aware background and a minimum viral fraction, since ambient viral RNA reached most cells of the infected cultures. It is important to mention that viral reads alone cannot separate replication from phagocytosed virus.

Infection split the Kupffer-like compartment into infected non-producing cells, interferon-producing cells and interferon-responding bystanders (Figure 3). Type III interferon came largely from hepatic cells, whereas type I interferon, TNF and IL-6 depended on macrophages, a division supported by both scRNA-seq and secreted cytokines. Interferon-producing cells were almost all infected (97%), while bystanders were mostly uninfected (8%) and carried the strongest ISG response, a pattern compatible with paracrine protection of uninfected cells. Infected hepatic and Kupffer-like cells had lower ISG scores than uninfected neighbors in the same culture, though higher than uninfected cultures, consistent with DENV antagonism of interferon signaling such as NS5-mediated STAT2 degradation ^12^; paracrine exposure and host transcriptional shutoff remain alternative explanations that we did not separate. Translational control could add a further layer that transcript measurements cannot see. Non-coding viral RNAs of the *Flaviviridae* block translation of interferon and ISG mRNAs even when these are transcriptionally induced ^49,61^, and hepatitis C virus is thought to persist in the liver by attenuating ISG protein expression despite normal ISG mRNA induction ^49^. The interferon and ISG transcript levels measured here may therefore overestimate the protein-level response of infected cells. Resolving this will require measuring translation rather than transcript abundance. Ribosome profiling of infected human cells revealed precisely this form of regulation, in which type I interferon and ISG mRNAs accumulate while their translation is selectively suppressed ^62^, and applying single-cell ribosome profiling to infected organoids would make it possible to assign such regulation to individual cell types and, within the Kupffer-like compartment, to the infected, interferon-producing and bystander states we define here.

Unexpectedly, macrophages sustained infectious virus. In LO, supernatant titers fell to the detection limit by 72–96 hpi, whereas LO-Mac maintained ∼10⁵ PFU/mL through 96 hpi, in both a one-step growth curve at MOI 5 and a multi-step curve at MOI 0.2, and despite the stronger interferon and inflammatory response (Figure 4). Several explanations are compatible with our data and are not mutually exclusive. Infected macrophages may act as a reservoir, since 88% of non-responding Kupffer-like cells were infected. Hepatic cell loss may contribute to the decline in LO, where HNF4α⁺ cells were no longer detected at 96 hpi, so, in LO-Mac, macrophages may instead protect the hepatic compartment. Secreted regulatory signals may restrain antiviral programs locally, and the bystander Kupffer-like cells expressed *IL10* (Figure 3G). Our data do not show which cell type releases infectious virus, and viral antigen persisted in LO even when titers were undetectable. Because DENV infection of primary Kupffer cells is reported to be abortive ^20^, whether the macrophages here release infectious virus or sustain infection indirectly remains open. Serotypes behaved differently in the same system: DENV-3 lost infectious virus by 72 hpi whereas DENV-1, DENV-2 and DENV-4 did not, and the magnitude of the interferon and proinflammatory response did not predict this outcome (Figure 5). We used a single isolate per serotype, so these differences are not yet attributable to serotype as such. Clinical studies report conflicting links between serotype and liver injury ^4,11^, and a platform in which isolate, dose and timing are fixed offers a way to separate viral from host factors.

The reporter virus (DENV-2/mScarlet) turns this platform into a live readout (Figure 6). Normalizing mScarlet to organoid area gives per-organoid kinetics comparable across wells even though tissue amount varies. NITD008 and sofosbuvir reduced the signal at concentrations ∼10–20-fold above their two-dimensional EC50 values, as expected when diffusion, matrix and protein binding limit exposure, whereas the NS3–NS4B inhibitor mosnodenvir had no significant effect even at doses ∼1,600-fold above its reported EC50. This discrepancy cannot yet be assigned to MOI, timing of treatment, exposure in three-dimensional tissue or the reporter construct, and argues for testing this compound in the platform under other conditions. Most flavivirus reporter viruses use luciferases, which report a bulk signal and require substrate; mScarlet instead allows live imaging of individual organoids over time, with a readout that did not detectably alter organoid size, and NucSpot provides a cytopathic readout in the same experiment. Because reporter stocks are produced by transfecting in vitro transcribed RNA into C6/36 cells, the strategy extends to infectious clones of other flaviviruses, including isolates from emerging outbreaks. Together this establishes live antiviral testing in human liver tissue that retains its own resident macrophage compartment, the same organoid followed before, during and after treatment, rather than a population endpoint.

The value of the platform grows with each DENV isolate tested. When a new one emerges, it can be introduced into LO-Mac directly, and its behavior (tropism, kinetics, the maintenance of infectious virus, and the cytokine response of the macrophage compartment) measured against isolates already characterized under identical conditions. A panel assembled this way accumulates comparative data that patient studies cannot provide, because isolate, dose, timing and immune history are fixed rather than inferred. Because the same organoid reports infection and hepatic injury simultaneously, antivirals and supportive medications can be evaluated against each isolate in the tissue the drug acts upon. We propose that such isolate-resolved testing in LO-Mac offers a tractable way to link a given DENV isolate to its effect on the liver and its drug response in a controlled human system.

Two directions follow. First, DENV outcomes vary widely between individuals, and chronic comorbidities including diabetes, hypertension and obesity are associated with more severe disease ^63–65^, yet these conditions co-occur in patients and their individual contribution is difficult to disentangle. LO and LO-Mac allow the infection, the immune compartment and the tissue environment to be varied under defined conditions, so the platform could be used to test how metabolic stress, co-infection or immune modulation alter the liver response to DENV. Second, the central feature of our model, an isogenic pair of liver organoids that differ only in the presence of Kupffer-like macrophages, is not specific to DENV. Kupffer cells shape many liver conditions, from steatotic and metabolic liver disease to fibrosis, drug-induced liver injury and other hepatotropic infections ^66^, yet their specific contribution is hard to isolate in human tissue, because it is normally confounded by accompanying changes in the surrounding parenchyma. By holding the hepatic compartment essentially constant, LO and LO-Mac make it possible to attribute a phenotype directly to the macrophage compartment, and should allow the role of liver-resident macrophages to be dissected across these non-viral disorders.

Our study has limitations: all organoids derive from one hiPSC line and lack adaptive immunity, antibodies and perfusion, so antibody-dependent enhancement and vascular leakage cannot be studied; EC were under-represented in the scRNA-seq; and each serotype is represented by a single isolate. Future work will aim to define the cellular source of infectious virus, to add T and NK cells, and to extend the platform to Zika, West Nile and yellow fever viruses. In sum, our work establishes an isogenic human liver model containing resident macrophages and indicates that these cells sustain, rather than restrict, DENV infection of human liver tissue.

## Declaration of generative AI and AI-assisted technologies in the writing process

During the preparation of this work the authors used ChatGPT and Claude in order to improve only the text. After using this tool, the authors reviewed and edited the content as needed and take full responsibility for the content of the publication.

## Acknowledgments

We thank the core facilities at the Stowers Institute including Anoja Perera, Hua Li, Rhonda Egidy, Michael Peterson and all members of the Bazzini laboratory for their intellectual and technical support. We thank Andrea V. Gamarnik (Fundación Instituto Leloir–IIBBA–CONICET, Buenos Aires, Argentina) for generously providing the DENV-2 16681 infectious clone and for her advice throughout this work. The following reagents were obtained through BEI Resources, NIAID, NIH, as part of the WRCEVA program: Dengue Virus Type 1, UIS 272, NR49714; and Dengue Virus Type 4, PR 0665740, NR49757. The following reagents were obtained through BEI Resources, NIAID, NIH: Dengue Virus Type 2, DENV2/US/BIDV594/2006, NR43280; and Dengue Virus Type 3, DENV3/US/BIDV1043/2006, NR43282. This study was supported by the Stowers Institute for Medical Research. AAB was awarded a US National Institutes of Health grant (NIH-1R35GM161459). This work was performed as part of post-doctoral training for HMP at the Stowers Institute for Medical Research. HMP was awarded with PEW Latin American Fellowship.

## Author contributions

H.M.P. and A.A.B. conceived the project and designed the research.

H.M.P., Y.W., L.A.C. and C.Z. cultured and developed the liver organoids.

J.E.J. and H.M.P. performed flow cytometry.

H.M.P. and S.H. performed microscopy.

H.M.P. and N.Z. performed culture of all DENV serotypes.

H.M.P. and N.Z. performed DENV-4 sequencing.

H.M.P., L.M. and S.M. performed reporter imaging and quantification.

H.M.P., A.S. and D.W. performed single-cell RNA sequencing and analysis.

H.M.P., S.M. and D.W. performed data analysis.

H.M.P. and A.A.B. wrote the manuscript with input from the other authors.

All authors reviewed and approved the manuscript.

---

**Supplementary Figure 1.**
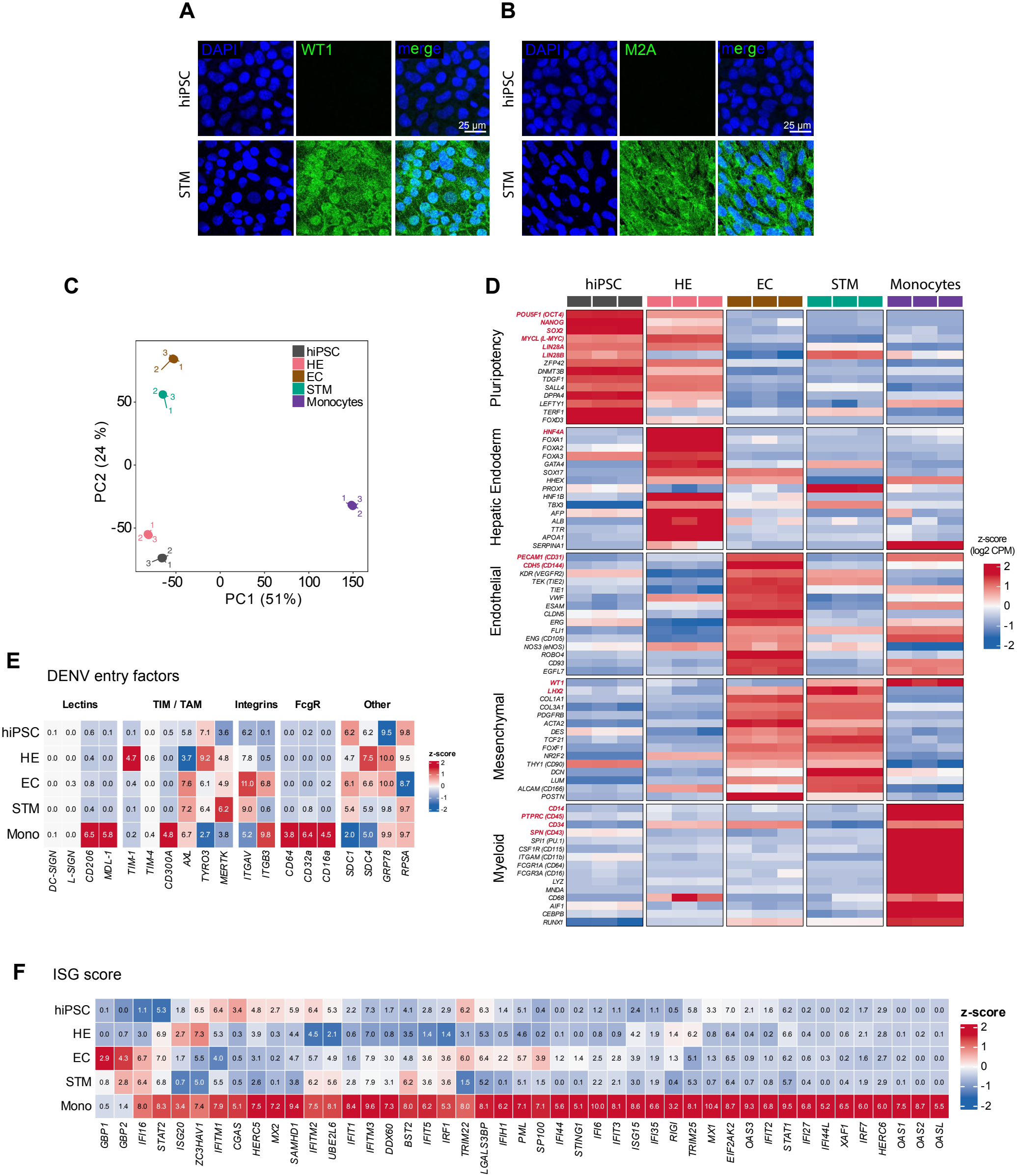
Additional characterization and transcriptomic profiling of hiPSC-derived progenitors. **(A)** Immunofluorescence for DAPI (blue) and WT1 (green) in hiPSC and STM; scale bar, 25 µm. **(B)** Immunofluorescence for DAPI and M2A in hiPSC and STM; scale bar, 25 µm. **(C)** Principal component analysis of bulk RNA-seq profiles (PC1, 51%; PC2, 24%) colored by cell type; n = 3 biological replicates per population. **(D)** Heatmap of z-scores (log_2_ CPM) for lineage marker genes grouped by signature (pluripotency, hepatic endoderm, endothelial, mesenchymal, myeloid) across replicates; representative markers highlighted in red. **(E)** Heatmap of mean z-scores for individual DENV entry-factor genes grouped by category (lectins, TIM/TAM, integrins, FcγR, other) across cell types. **(F)** Heatmap of mean z-scores for individual interferon-stimulated genes across cell types.

**Supplementary Figure 2.**
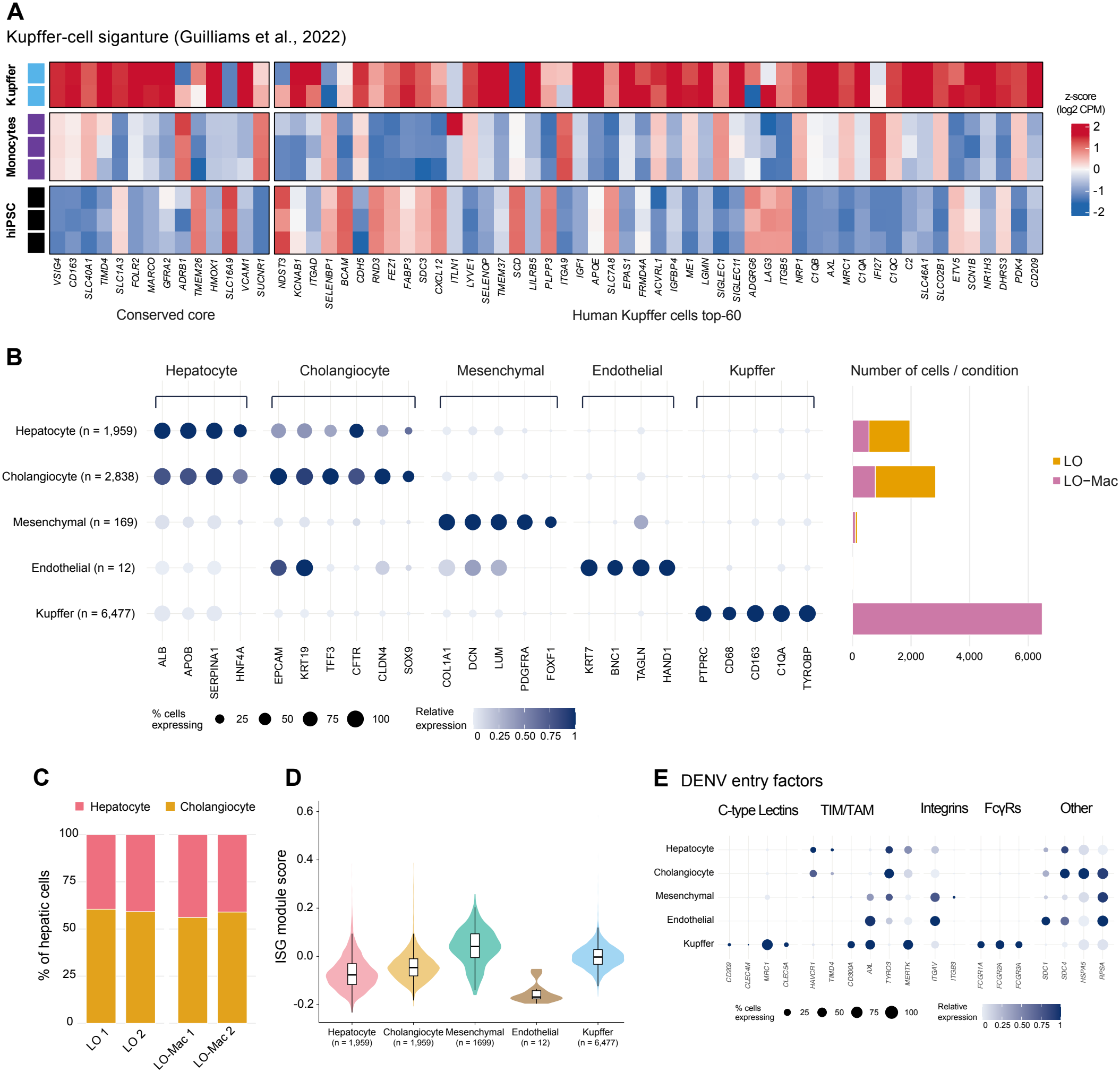
Transcriptomic characterization of Kupffer-like cells and of LO and LO-Mac by single-cell RNA-seq. **(A)** Heatmap of the human Kupffer-cell signature (Guilliams et al., 2022; z-score of log_2_ CPM) in sorted Kupffer-like cells, hiPSC-derived monocytes and hiPSC, shown as the conserved core and the top-60 human Kupffer-cell genes. **(B)** Dot plot of marker genes across scRNA-seq populations (hepatocyte, cholangiocyte, mesenchymal, endothelial, Kupffer); dot size, percent of cells expressing; colour, relative expression. Right: number of cells per condition (LO, LO-Mac). **(C)** Proportion of hepatocyte-like and cholangiocyte-like cells among HE-derived (hepatic) cells per sample (LO 1, LO 2, LO-Mac 1, LO-Mac 2). **(D)** Interferon-stimulated gene (ISG) module score per scRNA-seq population (violin plots; number of cells per population indicated). **(E)** Dot plot of DENV entry-factor genes across scRNA-seq populations, grouped by category (C-type lectins, TIM/TAM, integrins, FcγRs, other); dot size, percent of cells expressing; colour, relative expression.

**Supplementary Figure 3.**
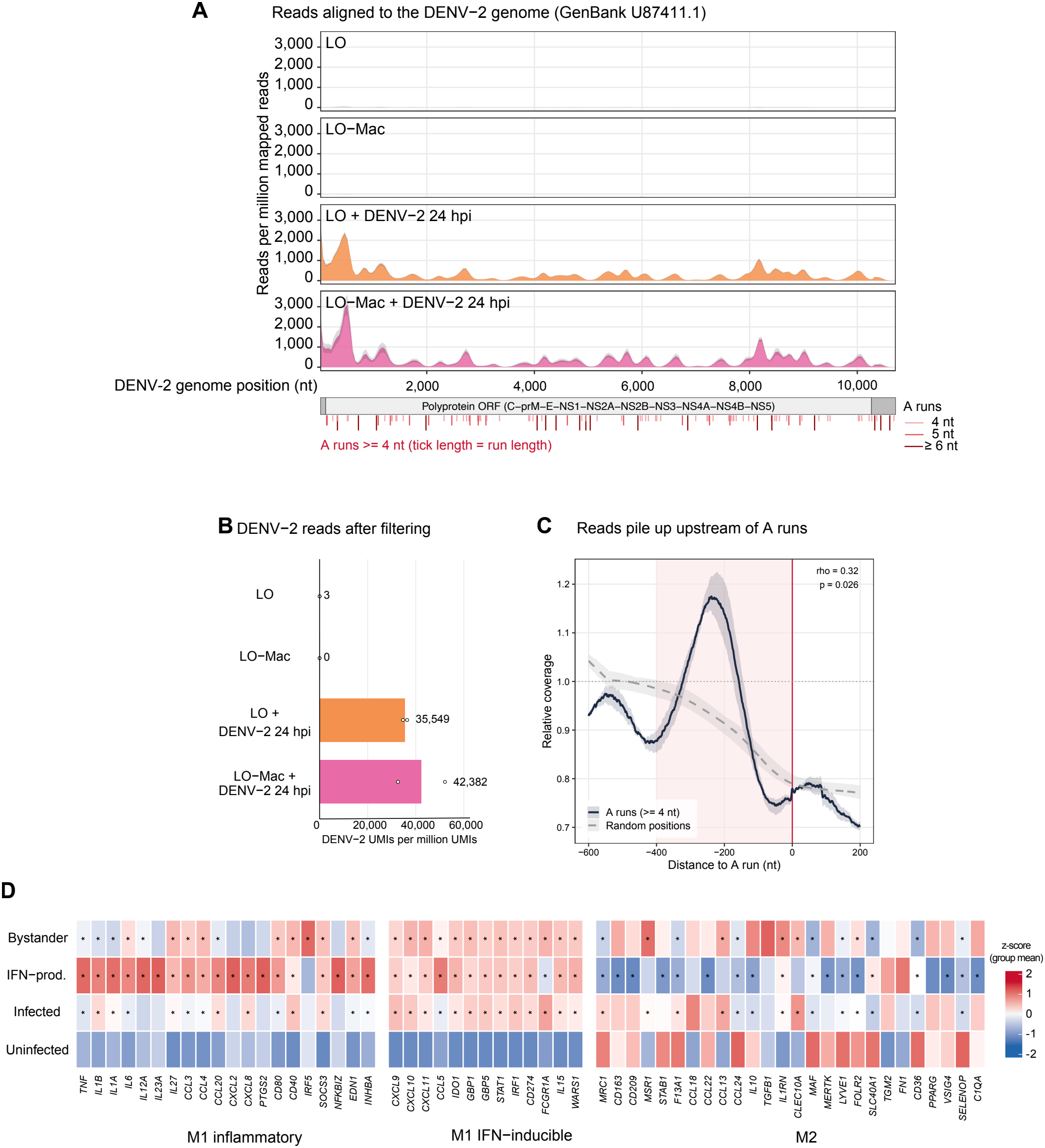
Capture of DENV-2 reads by 3′ scRNA-seq and macrophage polarization states. **(A)** DENV-2 reads along the viral genome (GenBank U87411.1), as reads per million mapped reads, for LO, LO-Mac, LO + DENV-2 and LO-Mac + DENV-2 at 24 hpi. Below: the DENV-2 polyprotein ORF and the positions of genomic A runs ≥ 4 nt (tick length proportional to run length). **(B)** DENV-2 UMIs per million total UMIs per condition after filtering (LO, 3; LO-Mac, 0; LO + DENV-2, 35,549; LO-Mac + DENV-2, 42,382). **(C)** Relative read coverage as a function of distance to genomic A runs (≥ 4 nt), compared with random positions. Coverage is enriched ∼200–250 nt upstream of the A runs (Spearman ρ = 0.32, permutation p = 0.026). **(D)** Heatmaps of gene expression (z-score of the group mean) for M1-inflammatory, M1 IFN-inducible and M2 gene sets across Kupffer-like states (uninfected, infected, IFN-producing, bystander IFN-responding).

**Supplementary Figure 5.**
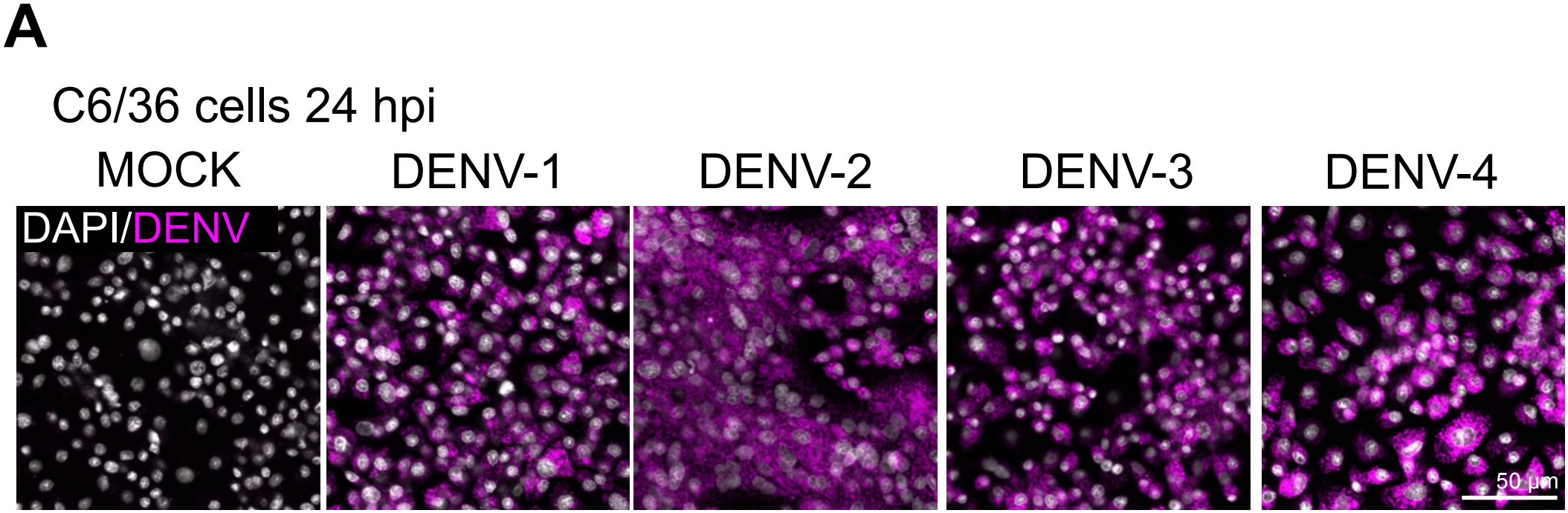
Amplification of the DENV serotype isolates in mosquito cells. **(A)** Immunofluorescence of C6/36 mosquito cells at 24 hpi, mock-infected or infected with each DENV serotype (DENV-1 to DENV-4), stained for DAPI (grey) and DENV antigen (magenta); scale bar, 50 µm.

**Supplementary Figure 6.**
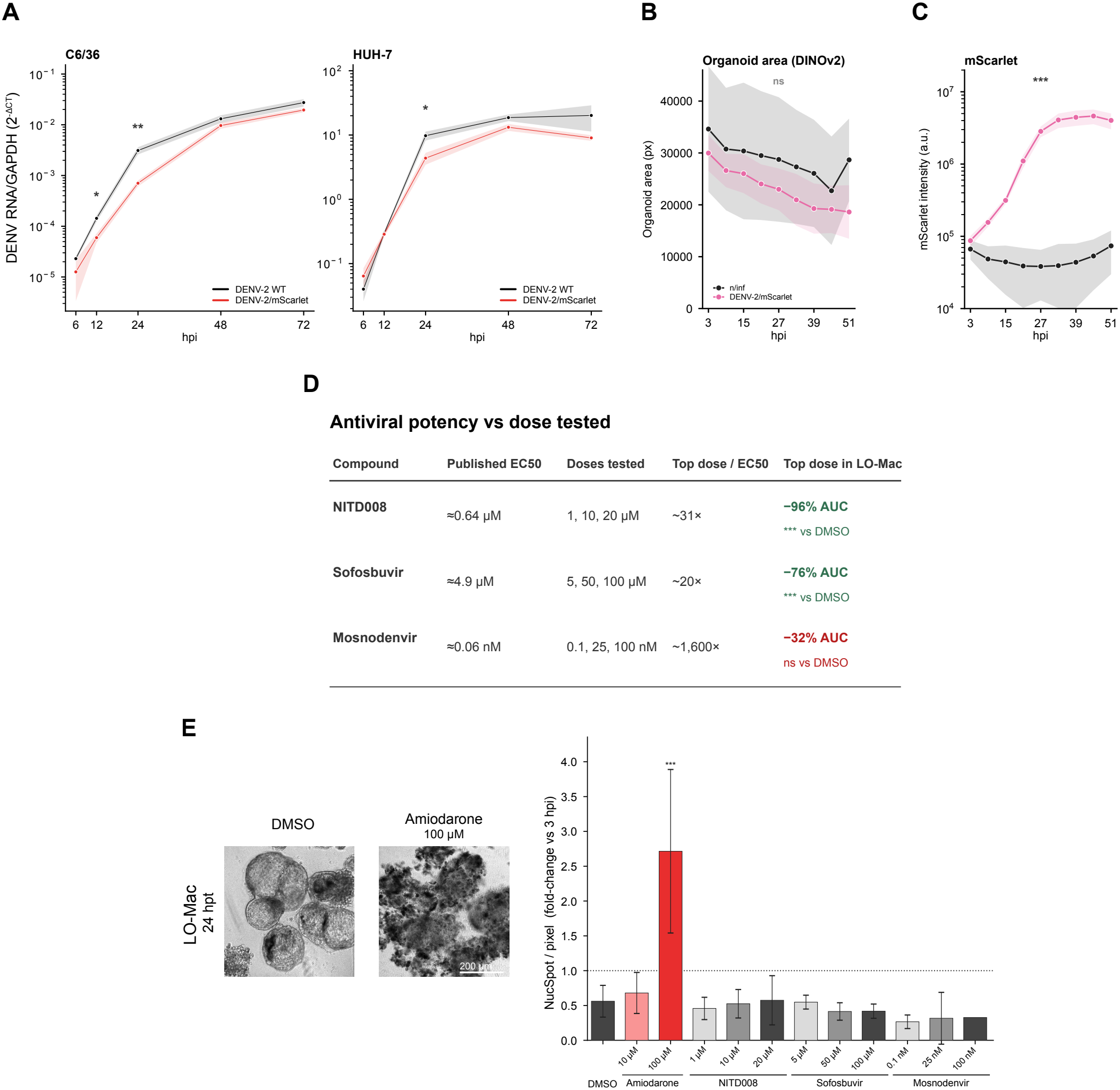
Characterization of the DENV-2/mScarlet reporter and antiviral controls. **(A)** DENV RNA relative to GAPDH (2^−ΔCT^) for wild-type DENV-2 and DENV-2/mScarlet in C6/36 and HuH-7 cells over 6–72 hpi (mean ± SD; n = 3 biological replicates). Compared at each time point by Welch’s t-test on log_10_ with Holm correction; *p < 0.05, **p < 0.01. **(B)** Organoid area (DINOv2 segmentation, pixels) of infected versus non-infected LO-Mac over 3–51 hpi (mean ± SD; n = 5 wells); ns, not significant. **(C)** Total mScarlet intensity (a.u.) of infected versus non-infected LO-Mac over 3–51 hpi (mean ± SD; n = 5 wells), before normalization to organoid area; ***p < 0.001 (Welch’s t-test on the per-well area under the curve). **(D)** Antiviral potency versus dose tested: published EC50, doses tested, highest dose relative to EC50, and the effect of the highest dose in LO-Mac (change in mScarlet area under the curve and significance versus DMSO) for NITD008 (−96%, ***), sofosbuvir (−76%, ***) and mosnodenvir (−32%, ns). **(E)** Cytopathic-effect control. Left: brightfield of LO-Mac at 24 h post treatment (hpt) with DMSO or amiodarone (100 µM, positive control); scale bar, 200 µm. Right: NucSpot signal per organoid area (fold change versus 3 hpi) for DMSO, amiodarone and the three antivirals at the indicated doses (mean ± SD; n = 5 wells). Each condition was compared with DMSO by Dunnett’s test; ***p < 0.001.

## Methods

### Cell lines

C6/36HT cells (*Aedes albopictus* larval cell line, CVCL_VH42), adapted for growth at 33 °C ^67^, were cultured in Leibovitz’s L-15 medium supplemented with 10% fetal bovine serum, 100 U/ml penicillin, 100 µg/ml streptomycin, 0.3% tryptose phosphate broth, 0.02% glutamine, 1% minimal essential medium (MEM) non-essential amino acids solution, and 0.25 µg/ml amphotericin B (Fungizone). Huh-7 cells (human hepatocellular carcinoma cell line, CVCL_0336; Applied Biological Materials, T8973) were cultured at 37 °C and 5% CO₂ in Dulbecco’s Modified Eagle’s high-glucose Medium (4,500 mg/liter) supplemented with 10% fetal bovine serum, 100 U/ml penicillin and 100 µg/ml streptomycin. BHK-21 cells (BHK-21 [C-13], baby hamster kidney fibroblasts from the Syrian golden hamster, ATCC CCL-10), used for virus titration by plaque assay, were cultured at 37 °C and 5% CO₂ in α-MEM supplemented with 10% fetal bovine serum, 100 U/ml penicillin and 100 µg/ml streptomycin.

### hiPSC culture

The hiPSC line WTC-11 (Coriell Institute, NIGMS Human Genetic Cell Repository, GM25256), reprogrammed from fibroblasts with episomal vectors encoding OCT3/4, shp53, SOX2, KLF4, L-MYC and LIN28, was obtained from Coriell in September 2021. Cells were maintained feeder-free on Growth Factor Reduced Matrigel (Corning, #354230; diluted 1:80 in DMEM/F12) in mTeSR Plus medium (STEMCELL Technologies, #100-0276, basal medium with 5X supplement) at 37 °C and 5% CO₂, with medium changes every day or every other day, using a protocol adapted from the Allen Institute for Cell Science protocol for WTC-derived lines (version 1.5, 2017). Cells were passaged at 70–85% confluency as single cells: after washing with DPBS, they were detached with ESGRO Complete^TM^ Accutase (Millipore, SF006) for 5 min at 37 °C, triturated gently, centrifuged at 300 × g for 5 min and resuspended in medium supplemented with 10 µM ROCK inhibitor Y-27632 (ATCC, #ACS-3030). Cells were counted and seeded onto freshly coated plates at ∼1 × 10⁴ cells/cm² (1 × 10⁵ cells per well of a 6-well plate), and ROCK inhibitor was removed after 24 h. For cryopreservation, cells were frozen at 1 × 10⁶ cells per vial in mTeSR Plus with 30% KnockOut Serum Replacement and 10% DMSO, kept at −80 °C in a freezing container Mr. Frosty^®^ Freezing Container (Thermo Fisher, cat# 5100-0001) for 24 h and then stored in liquid nitrogen.

### Differentiation of hepatic endoderm and septum transversum mesenchyme

Hepatic endoderm (HE) and septum transversum mesenchyme (STM) were generated from hiPSCs as described by Takebe et al. (2017), with modifications ^27^. For HE, hiPSCs expanded on 10-cm dishes (seeded at 6–6.5 × 10⁵ cells per dish 3–4 days earlier) were dissociated with Accutase and seeded at 5 × 10⁶ cells per 10-cm dish (∼9 × 10⁴ cells/cm²) on Matrigel-coated plates. Differentiation was induced for 6 days in RPMI-1640 supplemented with 1% B27 (Thermo Fisher, #17504044), 100 ng/ml Activin A (Bio-Techne, 338-AC-050) and 50 ng/ml WNT3a (R&D 5036-WN-010/CF); on the day of plating, the medium also contained 10 µM Y-27632 and 1 mM sodium butyrate (Sigma). Cells were then cultured for 2 days in RPMI-1640 with 1% B27, 20 ng/ml BMP4 (Bio-Techne, 314-BP-020/CF) and 10 ng/ml FGF2 (Bio-Techne, BT-FGFB-100). The medium was changed daily, and cells were harvested on day 8. Each 10-cm dish yielded approximately 4 × 10⁶ cells (about 85% of the seeded cells), with 85–90% viability. For STM, hiPSCs were dissociated with Accutase and seeded at 4 × 10⁵ cells per 10-cm dish in mTeSR Plus on Matrigel-coated plates one day before induction. Mesoderm was induced for 1 day in DMEM/F12 with 1% GlutaMAX and 1% B27 containing 8 µM CHIR99021 (STEMCELL Technologies, 100-1042) and 25 ng/ml BMP4, followed by 3 days in the same basal medium with 2 ng/ml Activin A and 10 ng/ml PDGF-BB (Bio-Techne, 220-BB-010). Cells were then cultured for 3 days in StemPro-34 SFM (Gibco, #10639011) supplemented with 10 ng/ml FGF2 and 10 ng/ml PDGF-BB. The medium was changed daily, and cells were harvested on day 7. Each 10-cm dish yielded approximately 1.2 × 10⁶ cells, with >90% viability.

### Differentiation of endothelial cells and monocytes

Endothelial cells (EC) and monocytes were generated with the STEMdiff Endothelial Differentiation Kit (STEMCELL Technologies, #08005, used with STEMdiff Mesoderm Induction Medium, #05220) and the STEMdiff Monocyte Kit (#05320), following the manufacturer’s instructions with the parameters described below. For EC, on day 0, hiPSCs maintained in mTeSR Plus were dissociated with Accutase and seeded as single cells at 1 × 10⁵ cells per well of a 6-well plate (about 1 × 10⁴ cells/cm²) on Growth Factor Reduced Matrigel-coated plates (Corning, #354230) with 10 µM ROCK inhibitor Y-27632. Cells were cultured in STEMdiff Mesoderm Induction Medium on days 1 and 2 (3 mL per well, changed daily) and in STEMdiff Endothelial Induction Medium on days 3 to 6 (4 mL per well, changed every other day). On day 6, cells were dissociated with Accutase and one well yielded approximately 5 × 10⁶ cells with 95% viability. Cells were replated at 1 × 10⁵ cells per well of a 6-well plate (about 1 × 10⁴ cells/cm²) on plates coated with the kit’s Animal Component-Free Cell Attachment Substrate (#07130), in STEMdiff Endothelial Expansion Medium (Expansion Basal Medium with 5X Supplement and 12.5 µg/mL heparin (STEMCELL, #07980); 2 mL per well). Cells were passaged once more on day 11 with an animal-component-free dissociation reagent (STEMCELL Technologies, #05426) and replated at 1–1.2 × 10⁵ cells per well of a 6-well plate. On day 14, one well yielded approximately 7 × 10⁵ cells with >95% viability. The proportion of CD31⁺CD144⁺ cells was determined by flow cytometry (Figure 1D). For monocytes, on day −1, hiPSC colonies maintained in mTeSR Plus were washed with DPBS, treated with a 0.5 mM EDTA-based dissociation reagent for 1 min at 37 °C and gently scraped as aggregates, which were counted (aggregates of at least 50 µm) and seeded in mTeSR Plus at about 100 aggregates per well of a Matrigel-coated 6-well plate (about 10 aggregates/cm²). On day 0, cells were switched to STEMdiff Hematopoietic Medium A (2.5 mL per well), with a half medium change on day 2 (1.25 mL). On day 3, the medium was replaced with Medium B (2.5 mL per well), with a half medium change on day 5 (1.25 mL). From day 7, cells were cultured in monocyte differentiation medium (StemSpan SFEM II with Monocyte Differentiation Supplement; 2 mL per well), changed on day 9. Suspension cells were collected on day 11, earlier than the manufacturer’s suggested window (from day 14), to obtain less mature monocytes. At this stage, one 6-well plate yielded approximately 6 × 10⁶ cells with >90% viability. Differentiation was monitored by live-cell imaging in an Incucyte S3 system (Sartorius) (Supplementary Videos 1-4).

### Generation of LO and LO-Mac

LO and LO-Mac were generated following Li et al. (2024) ^30^, with hiPSC-derived monocytes in place of erythro-myeloid progenitors. HE (day 8), STM (day 7), EC (day 14) and monocytes (day 11) were harvested on the same day (day 0 of co-culture), counted and mixed. For LO, HE, STM and EC were combined at 2.5 × 10⁵ : 5 × 10⁴ : 5 × 10⁴ cells per well. For LO-Mac, monocytes were added at 5 × 10⁴ cells per well (HE:EC:STM:monocytes, 5:1:1:1). Cells were seeded in 24-well Elplasia black/clear round-bottom ultra-low-attachment microcavity plates (Corning, #4441) in 0.5 mL per well of LO medium with 10 µM ROCK inhibitor Y-27632. LO medium consisted of 50% KBM-VEC1 basal medium (Cosmo Bio, KJN-16030110) and 50% DMEM (Corning, 15-013-CV) supplemented with 0.5% FBS (PEAK, PS-FB2), 50 nM dexamethasone (Sigma, D4902), 10 ng/ml oncostatin M (Bio-Techne, 295-OM-010) and 10 ng/ml M-CSF (PeproTech, 300-25-10UG). For one full 24-well plate, this required 6.0 × 10⁶ HE cells (about 1.4 10-cm dishes), 1.2 × 10⁶ STM cells (about 1 dish), 1.2 × 10⁶ EC (about 2 wells of a 6-well plate) and, for LO-Mac, 1.2 × 10⁶ monocytes (about 1.2 wells of a 6-well plate). After 24 h, the medium was replaced with LO medium without ROCK inhibitor. Organoids were then cultured for 14 days post co-culture (dpc), with the medium changed every other day. At 13 dpc, the medium was replaced with LO medium without dexamethasone.

### Dissociation of LO and LO-Mac

Organoids were dissociated to single cells in two fractions. The culture medium in each Elplasia well was gently agitated by pipetting 4–5 times with a 1 mL tip, avoiding bubbles, and transferred together with the organoids to a 1.5 mL tube. After the organoids settled for 5 min, the supernatant, which contains the hematopoietic cells, was moved to a 15 mL collection tube. The well was rinsed with 1 mL of PBS to recover the remaining organoids, which were again allowed to settle, and the supernatant was added to the collection tube. The organoids were washed once more with 1 mL of PBS (4–5 gentle pipetting steps), allowed to settle, and the supernatant was added to the collection tube. Organoids were then incubated with 0.5 mL of Accutase for 20 min at room temperature, pipetting gently with a 1 mL tip every 10 min. After centrifugation at 50 × g for 1 min, the supernatant was transferred to the collection tube, and the remaining undissociated organoids were incubated with 0.5 mL of fresh Accutase for 10 min at room temperature with gentle pipetting. After a second centrifugation at 50 × g for 1 min, the supernatant was transferred to the collection tube. The remaining pellet was then washed with 1 mL of PBS (50 × g, 1 min), and the resulting supernatant was also collected. The pooled collection tube was centrifuged at 300 × g for 5 min, and the cell pellet was resuspended in 100 µL of PBS with 2% FBS. The same procedure was used to prepare single-cell suspensions for flow cytometry, cell sorting and single-cell RNA-seq.

### Flow cytometry and cell sorting

Differentiation of EC and monocytes was assessed by flow cytometry on a 5-laser Cytek Aurora (355, 405, 488, 561 and 640 nm) spectral cytometer; data were acquired with SpectroFlo v3.3.0 and analysed in FlowJo v10.10.0. EC were stained for CD31 (FITC, clone WM59, Thermo Fisher #11-0319-42, 1 μg/mL) and CD144/VE-cadherin (PE, clone 16B1, Thermo Fisher #12-1449-80, 2 μg/mL), with undifferentiated hiPSCs as negative control. Monocytes were stained for CD34 (PE, clone 581, BD Biosciences #555822, 0.25 μg/mL), CD43 (BV510, clone 1G10, BD Biosciences #563377, 1 μg/mL), CD45 (V450, clone HI30, BD Horizon #560367, 2 μg/mL) and CD14 (APC, clone M5E2, BD Pharmingen #555399, 2 μg/mL). The same protocol was used for EC, hiPSCs and monocytes. Per sample, 1 × 10⁵ cells were resuspended in 200 µL of PBS with 2% FBS and stained with each antibody at the indicated final concentration; unstained and single-stained controls were prepared in parallel. When cells were limiting, single-colour controls were prepared on VersaComp Antibody Capture Beads (Beckman Coulter #B22804) at the same antibody concentration. Samples (and beads) were incubated for 30 min on ice followed by 30 min at room temperature in the dark, without an intervening wash, then washed twice with 1 mL of PBS/2% FBS (500 × g, 10 min, 4 °C). Where indicated, cells were fixed in 4% paraformaldehyde in PBS (15 min, room temperature, dark), washed once (500 × g, 10 min, 4 °C), resuspended in 500 µL of PBS/2% FBS and kept on ice until acquisition. For Kupffer-like cell sorting, cells dissociated from LO and LO-Mac (see Dissociation of LO and LO-Mac) were stained for CD45 (V450, clone HI30, BD Horizon #560367, 2 μg/mL) and CD163 (BV605, clone GHI/61, BD Horizon #569202, 2 μg/mL) under the conditions above, and sorted on a 7-laser Thermo Fisher Bigfoot (349, 405, 445, 488, 561, 640 and 785 nm) spectral sorter with a 100 µm nozzle. LO, which lack macrophages, were used to set the CD45⁺CD163⁺ gate (Figure 2G). CD45⁺CD163⁺ cells (1,000 per replicate) were sorted directly into 7 µL of lysis buffer for Smart-seq mRNA amplification.

### Immunofluorescence

The same primary antibodies were used for 2D cultures and 3D organoids: HNF4α (Bio-Techne, PP-H1415-0C), CD31 (Bio-Techne, AF3628), CD144 (Thermo Fisher, 12-1449-82), WT1 (Cell Signaling Technology, 83535T), myosin IIA (Cell Signaling Technology, 3403T), LHX2 (GeneTex, GTX129241), CD68 (BioLegend, 333802; Cell Signaling Technology, 76437S) and, for DENV-2, the anti-flavivirus group antigen antibody 4G2 (Absolute Antibody, Ab00230-24.2), which recognizes the envelope protein of flaviviruses and therefore all four DENV serotypes. Appropriate fluorophore-conjugated donkey secondary antibodies specific to the respective primary antibody species were used (Biotium). Nuclei were counterstained with DAPI (BioLegend, 422801). For 2D cultures, hiPSCs were differentiated in µ-Slide 8 Well chambered coverslips (ibidi, #80826, ibiTreat) coated with Growth Factor Reduced Matrigel (Corning, #354230; 1:30 in DMEM/F12), and C6/36 and Huh-7 cells were grown in 24-well plates containing 1 cm² coverslips. Cells were fixed with 4% PFA for 20 min, permeabilized with 0.1% Triton X-100 for 1 h at room temperature, blocked with 0.2% gelatin in PBS (Sigma) for 1 h and incubated with primary antibodies for 1 h at room temperature, followed by secondary antibodies and DAPI. Samples were mounted in Mowiol. For 3D liver organoids, organoids were fixed with 4% PFA for 30 min at room temperature and transferred to glass slides (AVANTIK, SL6332-1), and all subsequent wash steps were performed on the slide under a the M80 Ergonomic Stereo Microscope (Leica). Organoids were permeabilized with 0.3% Triton X-100 in PBS for 1 h at room temperature, blocked with SuperBlock blocking buffer (Thermo Fisher Scientific, 37581) for 1 h at room temperature and incubated with primary antibodies overnight at 4 °C. Organoids were washed three times for 20 min with 0.1% Triton X-100 in PBS, incubated with secondary antibodies for 1 h at room temperature, counterstained with DAPI, washed twice with 0.1% Triton X-100 and once with PBS, and mounted in ProLong Gold Antifade Mountant (Invitrogen, P36934). To preserve organoid morphology, a custom-made spacer (∼0.2 mm thick) was placed between the slide and the cover glass (VWR, 48393-230). All fixed-sample fluorescence images were acquired on a Zeiss LSM 980 laser scanning confocal microscope (Axio Observer.7 inverted stand, 32-channel GaAsP spectral detector plus 2 MA-PMTs) controlled with ZEN 3.7. The system has 405, 445, 488, 561 and 649 nm diode/DPSS lasers, and the following objectives were used: Plan-Apochromat 20×/0.8 and C-Apochromat 40×/1.2 (water). Images were processed with Fiji and ZEN 3.7, and orthogonal views were generated as maximum-intensity projections. Wright-Giemsa staining of monocytes. Monocytes were stained with the Wright-Giemsa stain method (EMS, 26149 series) with modifications. Cells were transferred to glass slides (AVANTIK, SL6332-1) and air-dried completely. Slides were stained with Wright-Giemsa stain (EMS, 26149-01) for 4 min at room temperature, then two volumes of PBS, pH 6.5 (EMS, 26149-02) were added and the slides were stained for an additional 8 min at room temperature. Slides were rinsed with distilled water until the edges of the slide showed a faint pinkish red and air-dried. Slides were examined directly or, alternatively, dipped several times in xylene (Surgipath, 3803665) and coverslipped with Cytoseal 60 (Epredia, 8310-4) (Figure 1G). Images were acquired with a Hamamatsu Orca-R2 camera using Micro-Manager 1.4 on a Zeiss Axiovert 200 inverted microscope.

### Bulk RNA-seq

hiPSC, HE, EC, STM and monocytes were collected as 2.5 × 10⁵ cells per replicate (three independent replicates per cell type), lysed in TRIzol and total RNA was extracted with the Direct-zol RNA Miniprep kit (R2050). Kupffer cells were sorted from LO-Mac (CD45⁺CD163⁺, 1,000 cells per replicate, two replicates; see Flow cytometry) directly into lysis buffer. RNA was quantified with the Qubit RNA High Sensitivity assay (Thermo Fisher). Sequencing libraries were prepared from 100 ng of total RNA per sample, using the Watchmaker Genomics mRNA Capture Kit and RNA Library Prep Kit (7BK0001) at one-fifth of the recommended reaction volume, 1 µM xGen Stubby adapters with xGen UDI primers (Integrated DNA Technologies) and 13 PCR cycles, followed by purification with SPRIselect beads (Beckman Coulter). Because of the low yield of sorted Kupffer cells, their libraries were prepared from 1.45 and 1.97 ng of total RNA (day 11, two replicates) and re-amplified to a total of 18 PCR cycles. Libraries were pooled and sequenced as single-end 100-nucleotide reads on a Singular Genomics G4 sequencer (G4 F3 flow cell, 100 cycles) and demultiplexed with sgdemux v1.2.0, yielding 14.7–20.0 million reads per library. Reads were aligned to the human genome (GRCh38, Ensembl release 110 annotation) with STAR, with 85.5–88.1% of reads mapping uniquely, and gene-level counts (STAR) and TPM values (RSEM). Alignment and library quality metrics (ribosomal and intronic fractions, strand specificity, 5′–3′ coverage bias) were calculated with Picard CollectRnaSeqMetrics. Counts were analyzed in R 4.4 with edgeR and limma. Genes annotated as protein-coding or lncRNA and expressed at ≥ 1 count per million in at least two libraries (18,604 genes) were retained, normalized with the trimmed mean of M-values (TMM) method and converted to log2 CPM (prior count 2). Principal component analysis used the 2,000 most variable genes, and sample similarity was computed as Spearman correlation of log2 CPM. Marker gene expression is shown as z-scores of log2 CPM per gene, and expression of selected gene sets (DENV-2 entry factors and interferon-stimulated genes) as mean log2 (CPM + 1) or log10 (TPM + 1) per cell type, without an expression filter. Gene-set differences between cell types were tested with limma-voom (genes filtered with filterByExpr, TMM-normalised) followed by camera and fry ^68^, using a cell-type-means design with contrasts against hiPSC (or Kupffer cells against monocytes); p-values were adjusted for multiple testing across all gene sets by the Benjamini–Hochberg method. The Kupffer cell signature was defined from the human liver cell atlas ^34^ as Kupffer genes expected to be up and monocyte genes expected to be down.

### Functional assays of organoids

Culture supernatants were collected from LO and LO-Mac at 0, 6, 10 and 14 days post co-culture (dpc) for albumin, and at 3, 6, 10 and 14 dpc for urea and CYP3A4 measurements, using the supernatant of one well of organoids for each measurement. Human albumin was measured with the Human Albumin ELISA Kit (Thermo Fisher, EHALB) and urea with the Urea Assay Kit (Abcam, ab83362), according to the manufacturers’ instructions. CYP3A4 activity was measured with the P450-Glo CYP3A4 Assay (Promega, V9001) according to the manufacturer’s instructions using a Tecan infinite 2000 pro plate reader. Each value is the mean of two experimental replicates for an independent biological replicate (n = 3 for albumin; n = 4 for urea and CYP3A4). Values are shown as mean ± SD. LO and LO-Mac were compared at each time point (excluding the shared day 0 baseline) with a two-sample Welch t-test on the linear values, with Šidák correction across the time points tested (albumin: 6, 10 and 14 dpc; urea and CYP3A4: 3, 6, 10 and 14 dpc); ns, not significant; * p ≤ 0.05. Two-way ANOVA (time × condition, type II sums of squares) was also performed and showed a significant effect of time for all three assays (p < 0.002) but no effect of condition or time × condition interaction (all p > 0.09). For indocyanine green (ICG) uptake, LO or LO-Mac were incubated in medium containing ICG (2 mg/mL; Daiichi Sankyo) at 37 °C for 4 h. Organoids were collected from the wells by gentle pipetting, washed three times with PBS and imaged immediately with a LEICA MC170 HD microscope. For ICG release, the collected organoids were transferred to 24-well IBIDI plates with fresh medium and incubated at 37 °C for 24 h, then imaged.

### Viruses

DENV-2 strain 16681 was produced from a full-length infectious clone (GenBank U87411.1) kindly provided by Dr. Andrea Gamarnik (Leloir Institute, Argentina). The plasmid was linearized with XbaI and used as a template for in vitro transcription with T7 RNA polymerase in the presence of the m7GpppA cap analogue, and the RNA was transfected into C6/36HT cells with Lipofectamine™ MessengerMAX™ in Opti-MEM, as described previously ^49,54^. The DENV-2 mScarlet reporter virus was produced in the same way. DENV-1 (UIS272, GenBank OR389009), DENV-2 (BID-V594, EU482725), DENV-3 (BID-V1043, EU482555) and DENV-4 (PR06-65-740, PZ831218) clinical isolates, each derived from a patient sample, were obtained from BEI Resources (catalog numbers NR-49714, NR-43280, NR-43282 and NR-49757, respectively). Viral stocks were generated by infecting C6/36HT cells at a MOI of 0.5 and harvesting the supernatant 5–7 days post infection, clarification and storage at −80 °C. Titers were determined by plaque assay in BHK-21 cells. Cells were seeded in 24-well plates, infected with ten-fold serial dilutions of virus and overlaid with semi-solid α-MEM containing 0.8% carboxymethyl cellulose (Sigma-Aldrich) and 5% FBS. After incubation at 37 °C for 7 days (DENV-1, DENV-2 isolate and DENV-3) or 9 days (DENV-2 infectious-clone virus and DENV-4), cells were fixed with 10% formaldehyde (500 µL per well) for 45 min at room temperature, washed five times with water, stained with crystal violet (0.1% crystal violet in 21% ethanol) for 20 min, washed five times with water, and plaques were counted to calculate plaque-forming units (PFU) per mL. For infection, Huh-7 cells, hiPSCs, hepatic endoderm, septum transversum mesenchyme, endothelial cells and monocytes, LO and LO-Mac were infected with DENV-2 16681 or the reporter virus at a multiplicity of infection (MOI) of 5. The multi-step growth curve and the infections with the DENV-1 to DENV-4 isolates were performed at an MOI of 0.5. LO and LO-Mac were infected at 14 dpc, and dexamethasone was removed from the medium one day before infection. To calculate the MOI, organoids from a representative well were dissociated, yielding approximately 2 × 10⁵ cells per well, and this number was used to calculate the amount of virus (approximately 1 × 10⁶ PFU per well for an MOI of 5 and 1 × 10⁵ PFU per well for an MOI of 0.5). Organoids were infected in a final volume of 150 µL of viral stock diluted in LO medium for 2 h; the inoculum was then removed, and the organoids were cultured in LO medium without dexamethasone. Two-dimensional cultures were infected under the same conditions (2 h of inoculation with viral stock diluted in their culture medium).

### Cloning of the DENV-2/mScarlet reporter

The reporter was designed on the DENV-2 16681 infectious clone following the strategy used for previous DENV and ZIKV reporter viruses ^49,54^. The coding sequence of mScarlet-I, flanked by two foot-and-mouth disease virus (FMDV) 2A sequences, was inserted after the first 35 amino acids of the capsid protein (CΔ), which carry the cis-acting RNA elements required for genome replication, and the full-length capsid was re-expressed downstream of the second 2A sequence, so that the polyprotein is cleaved into CΔ–2A, mScarlet-I–2A and the full-length capsid. A 1,226-bp synthetic fragment containing the T7 promoter, the 5′ UTR, this cassette and the full-length capsid-coding sequence, flanked by MluI and NotI sites, was synthesised as a gBlocks Gene Fragment (Integrated DNA Technologies; sequence in Supplementary Table 1). The fragment was digested with MluI and NotI and ligated into the DENV-2 16681 infectious clone using the Quick Ligation Kit (NEB #M2200), and the ligation product was transformed into XL1-Blue competent cells (Agilent, #200150). The reporter plasmid was linearized with XbaI, transcribed in vitro and transfected into C6/36HT cells as described for the wild-type virus (see Viruses). mScarlet fluorescence was monitored on a ZOE fluorescent cell imager microscope, the virus was harvested when the whole monolayer was red, and titers were determined by plaque assay in BHK-21 cells as described above.

**Supplementary Table 1:**
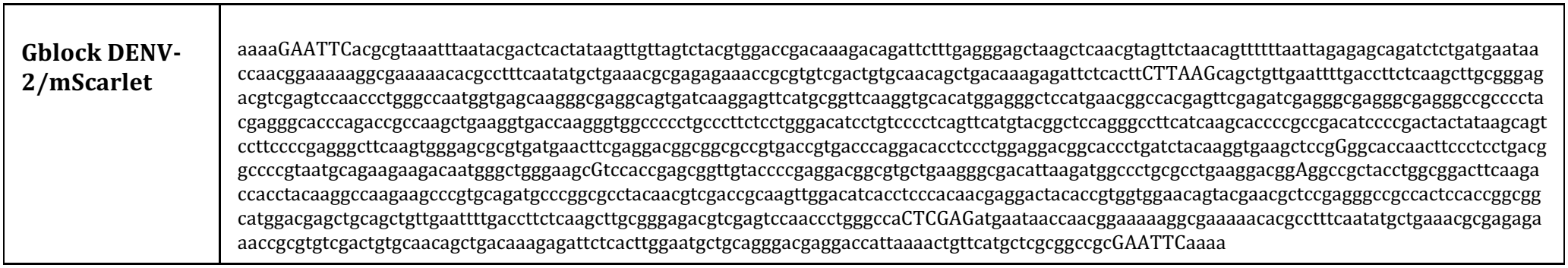

### DENV-4 genome sequencing and assembly

To obtain the genome sequence of the DENV-4 isolate PR06-65-740, Huh-7 cells in one well of a 48-well plate were infected with the isolate at an MOI of 1 and harvested in TRIzol reagent at 24 hpi. Total RNA was extracted with Direct-zol columns (Zymo Research) as described above and quantified with a Qubit fluorometer. Ribosomal RNA was depleted from 500 ng of total RNA with the Polaris Depletion Kit rRNA/Globin (Watchmaker Genomics, 7K0077), and a stranded library was prepared with the Watchmaker RNA Library Prep Kit (7K0078) with fragmentation at 85 °C for 5 min, xGen Stubby adapters (6 µM) and xGen UDI primers (Integrated DNA Technologies), 8 PCR cycles and purification with SPRIselect beads (Beckman Coulter). The library was sequenced on an Element Biosciences AVITI24 instrument (Freestyle flow cell, 2 × 75-nucleotide paired-end reads), yielding 18.3 million read pairs. Reads from both lanes were aligned to the human genome (GRCh38) with Bowtie2 2.5.1, and read pairs in which both mates were unaligned (1.1 million pairs) were retained with SAMtools 1.23.1 (flags -f 12 -F 256). These reads were assembled de novo with rnaSPAdes 4.0.0 in the viral mode (--rnaviral). The longest contig (10,615 bp; k-mer coverage 1,299×) was selected as the DENV-4 genome. The assembly was compared with the DENV-4 reference strain Haiti/0324/2014 (GenBank KT276273.1; 10,649 bp) with QUAST 5.2.0: it covered 99.7% of the reference as a single contig without misassemblies (1,140 mismatches per 100 kb and no indels). To verify coverage, the human-depleted reads were mapped back to the assembly with Bowtie2, and the read depth at each position was calculated with SAMtools depth (mean depth 2,920×; minimum 2×; maximum 5,382×). The genome was annotated with VIGOR4 (version 4.1.20220621, dengue virus reference database) through the BV-BRC web portal, which identified a single polyprotein coding sequence with all structural and nonstructural proteins (98–100% amino acid identity with the reference proteins).

### Infection kinetics

Huh-7 and C6/36HT cells were seeded in 48-well plates and infected with DENV-2 16681 (wild type) or the mScarlet reporter virus at MOI of 2. Samples were collected at 6, 12, 24, 48, 72 and 96 hours post infection (hpi). For viral RNA quantification, cells were lysed at each time point in MagMAX lysis buffer mixed with isopropanol (140 µL per sample) according to the manufacturer’s instructions. Total RNA was isolated with the MagMAX-96 Total RNA Isolation Kit (Thermo Fisher) on a KingFisher Flex instrument (Thermo Fisher), and cDNA was synthesised with SuperScript IV VILO Master Mix with ezDNase enzyme (Thermo Fisher). Quantitative PCR reactions were set up on a Tecan Freedom EVO 100 liquid-handling workstation with PerfeCTa SYBR Green FastMix, ROX (Quantabio) and the primers listed in Supplementary Table 2, and run on a QuantStudio 7 real-time PCR system (Applied Biosystems). DENV RNA was amplified with the pan-dengue primers described by Alm et al. (2014; doi:10.1371/journal.pntd.0003416), and was normalized to human GAPDH in Huh-7 cells and to *Aedes albopictus* 18S rRNA in C6/36HT cells. Viral RNA is expressed relative to the reference gene as 2−ΔCT, with ΔCT = CT(DENV-2) – CT, in three biological replicates per virus and time point. Wild-type and reporter virus RNA levels were compared at each time point by Welch’s t-test on log10 values, with Holm correction across time points, and overall replication (12–96 hpi) by the per-replicate area under the log10 curve; the 6 hpi time point was treated as a residual-inoculum control and excluded from the overall comparison.

**Supplementary Table 2:**
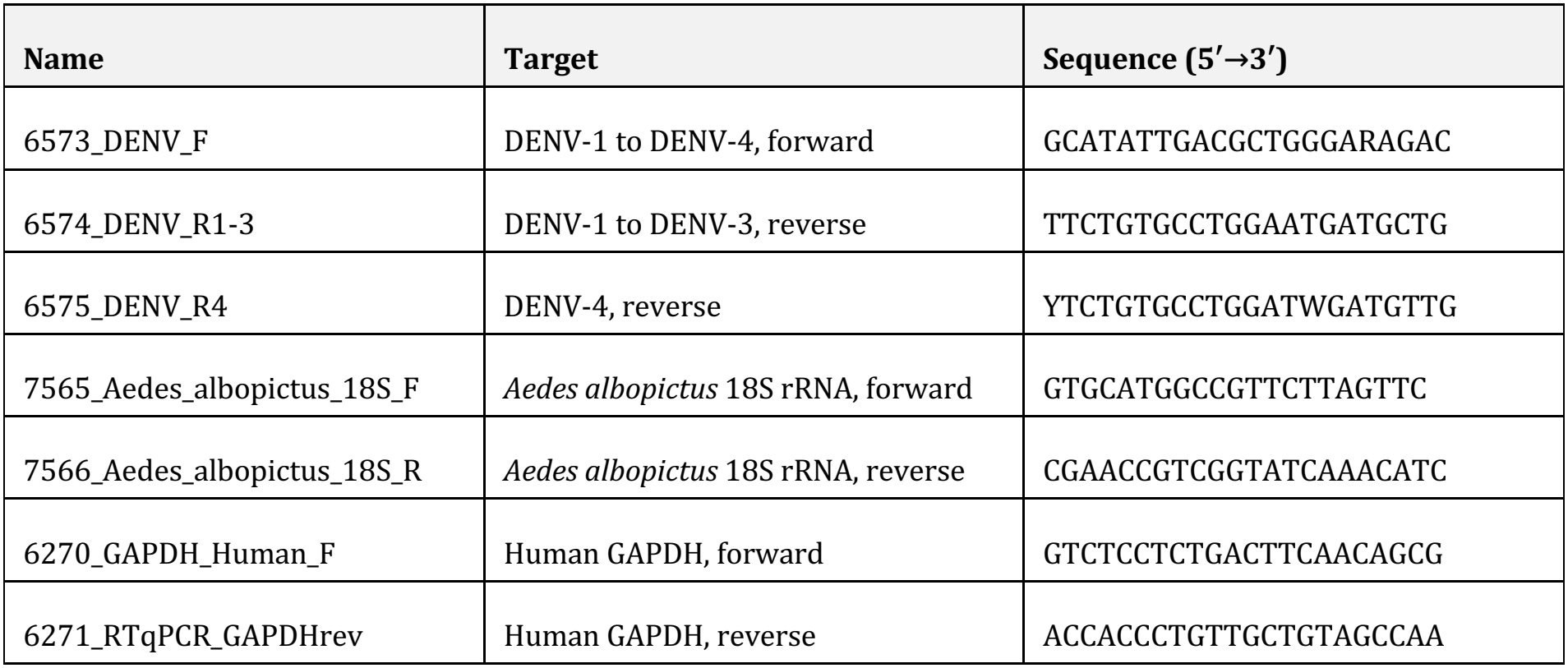

### Live imaging, antiviral treatment and cytopathic effect

LO-Mac were arranged at six organoids per well in PhenoPlate 384-well ultra-low-attachment glass-bottom plates (Revvity, 6057800). NucSpot 650/665 nuclear dye (Biotium, #41034) was added to all organoids at 13 dpc, and organoids were infected at 14 dpc with the DENV-2/mScarlet reporter virus at an MOI of 5 as described above (non-infected wells served as controls). Compounds were added 2 h after infection as 20× working solutions in culture medium (5 µL into 95 µL per well) prepared from 10 mM DMSO stocks: NITD008 (1, 10 and 20 µM; Tocris), sofosbuvir (5, 50 and 100 µM; TargetMol), mosnodenvir (0.1, 25 and 100 nM; TargetMol) and amiodarone as a positive control for toxicity (10, 50 and 100 µM; TargetMol). The DMSO vehicle control was matched to the highest DMSO concentration (1%), and untreated infected and non-infected wells were included on each plate. Plates were imaged live on an Opera Phenix spinning-disk confocal microscope (Revvity) equipped with an Andor Xyla sCMOS camera, using a 10× air objective (NA 0.4; 0.597 µm per pixel). mScarlet was excited with the 561 nm laser (570–630 nm emission), NucSpot with the 640 nm laser (650–760 nm emission), and organoids were additionally imaged in brightfield. Wells were imaged from 3 hpi every 6 h up to 51 hpi.

Images were corrected for flat-field and background and montaged into whole-well images. For each well and time point, the mean intensity of the mScarlet and NucSpot channels was calculated, and the lowest mean intensity across all frames and wells was subtracted as background. Organoids were segmented with a logistic regression classifier trained on DINOv2 pixel embeddings ^55^; positive and negative training pixels were selected by visual inspection. Detected organoid objects were filled and filtered by size, and the organoid area of each well was calculated as the total number of pixels classified as organoid. mScarlet signal was normalized to organoid area (background-corrected mScarlet divided by organoid area; mScarlet/organoid), which reports the average reporter signal within the organoids. Cytopathic effect was assessed from NucSpot intensity, expressed as the fold change of each well at 21 and 45 hpi relative to its own 3 hpi value and, in addition, normalized to organoid area. There were five wells per condition, and values are shown as mean ± SD. The area under the mScarlet/organoid curve (trapezoidal rule) was calculated per well; each drug was compared with the DMSO control by Dunnett’s test, and LO-Mac were compared with LO by Welch’s t-test (scipy.stats; two-sided; * p < 0.05, ** p < 0.01, *** p < 0.001). The same Dunnett’s test was applied to the NucSpot fold changes and to organoid area.

Image analysis was performed in Python using scikit-image and napari. Code is available at https://github.com/jouyun/2026_Pallares.git. Claude Code (Opus 5.5; Anthropic) was used to generate much of the organoid segmentation code, and the results were verified by a human analyst.

### Cytokine measurements

Culture supernatants were collected from LO and LO-Mac that were mock-infected or infected with DENV-2 (infectious clone, MOI 5) at 24 and 48 hpi and stored at −80 °C. Cytokines were measured with the LEGENDplex Hu Anti-Virus Response Panel 1 (13-plex) with V-bottom plate (BioLegend, 741270), following the manufacturer’s instructions. Beads were acquired on a Cytek Aurora spectral cytometer (as above). Concentrations (pg/mL) were calculated with the Data Analysis Software Suite for LEGENDplex™. The mean concentration of two wells containing LO medium alone was subtracted from every sample for each analyte, and negative values were set to zero. Values above the upper limit of quantification (ULOQ) were treated as lower bounds and set to the ULOQ for statistical analysis, and values below the lower limit of quantification (LLOQ) were set to LLOQ/2; the limits are specific to each analyte. Each condition comprised four wells of organoids. LO and LO-Mac were compared at each time point by Welch’s t-test on log10(pg/mL + 1), and p-values were adjusted for multiple testing across all comparisons by the Benjamini–Hochberg method. IFN-γ, IL-12p70 and GM-CSF were at or below the limit of quantification in all conditions and are not shown.

### Single-cell RNA-seq

#### Samples and library preparation

LO and LO-Mac, mock-infected or infected with DENV-2 (MOI 5) and collected at 24 hpi, were analyzed in two replicates per condition (LO, LO-Mac, LO + DENV-2 and LO-Mac + DENV-2), giving eight samples for downstream analysis. Four additional libraries, from LO co-cultured with day-18 monocytes (L05, L06, L11 and L12), were prepared and sequenced in the same run but were not carried into the downstream analysis, so twelve libraries were sequenced in total and eight were analyzed. Organoids were dissociated to single-cell suspensions as described above. Dissociated cells were assessed for concentration and viability via Luna-FL cell counter (Logos Biosystems). Cells deemed to be at least 80% viable were loaded on a Chromium X Single Cell instrument (10x Genomics). Four samples were multiplexed per chip channel by on-chip multiplexing (OCM; barcodes OB1–OB4), and three channels were run with the Chromium GEM-X OCM 3′ Chip Kit v4 4-plex and Gel Bead Kit (10x Genomics, 1000747 and 1000779) and the Dual Index Kit TT Set A (10x Genomics, 1000215), following the manufacturer’s protocol. Across these twelve libraries, between 4,358 and 8,798 cells per sample were loaded (targeted recovery of 2,615–5,000 cells per sample). Resulting cDNA and short fragment libraries were checked for quality and quantity using a 2100 Bioanalyzer (Agilent Technologies) and Qubit Fluorometer (Thermo Fisher Scientific). Libraries were pooled, and sequenced to a depth necessary to achieve at least 25,000 mean reads per cell on an Element Biosciences AVITI instrument (Freestyle flow cells; paired-end reads of 28 and 90 nucleotides, with two 10-nucleotide index reads) over two flow cells, which yielded 26,000– 35,000 cells per library and 62–85% of reads confidently mapped in cells. Downstream analyses were restricted to the eight experimental samples (LO, LO-Mac, LO + DENV-2 and LO-Mac + DENV-2, two replicates each).

#### Read processing and quality control

Reads were demultiplexed and aligned with Cell Ranger to the human genome (GRCh38, Ensembl release 110) to which the DENV-2 16681 genome (GenBank U87411.1) was added as an additional feature. Ambient RNA was removed with CellBender 0.3.2. Cells were retained with per-sample UMI cutoffs (2,000–5,000 UMIs), per-sample bounds on the number of detected genes and a mitochondrial fraction below 35%. Because heavily infected cells can have a high mitochondrial fraction, DENV-2-positive cells removed only for their mitochondrial fraction (< 80% mitochondrial reads, ≥ 250 genes) were re-examined: doublets were removed with scDblFinder (per sample), and the remaining cells were projected onto a reference PCA (30 PCs, 2,000 variable genes, mitochondrial and ribosomal genes excluded, expression normalized on non-mitochondrial UMIs) of the retained cells. Each cell took the label of the 30 nearest reference cells of the same condition (distance-weighted vote) and the median UMAP position of these neighbors; in a hold-out validation with 1,000 DENV-2-positive reference cells, 96.6% of the labels were recovered. In total, 23,831 cells were analyzed, including 522 rescued cells.

#### Normalization, integration, clustering and annotation

Each sample was normalized with SCTransform and the samples were integrated by reciprocal PCA with Seurat 5 (version: 5.3.0 for integration and clustering, 5.5.1 for downstream analyses). Clusters were identified on 50 principal components at a resolution of 0.3. The hepatic and Kupffer clusters were re-integrated and sub-clustered (hepatic, 40 PCs, resolution 0.1; Kupffer, 20 PCs, resolution 0.1), and the mesenchymal cells were sub-clustered with SCTransform v2 (20 PCs, resolution 0.6). Cell types and subclusters were annotated from marker gene expression. Hepatic subclusters were assigned a hepatocyte or cholangiocyte identity from marker detection, and subclusters of infected cells were assigned per cell with a cholangiocyte-minus-hepatocyte module score thresholded at the midpoint of the unambiguous subclusters. Kupffer subclusters were named from their interferon programs and viral load.

#### Doublets and ambient-dominated droplets

Doublets were identified per sample (each OCM sample forms its own droplets) with scDblFinder in random simulation mode and removed. Hepatic cells co-expressing at least three of eight macrophage genes were examined further: cells with about twice the UMI depth were treated as doublets, and low-UMI cells whose profile correlated better with the CellBender ambient profile than with any pure cell type were removed as ambient-dominated droplets.

#### DENV-2 classification

The percentage of viral UMIs per cell was calculated from the CellBender-corrected counts, and the viral feature was removed from the expression matrix for downstream analyses. A depth-dependent background was defined from the uninfected samples as the maximum viral fraction among uninfected cells with a similar total UMI count (±25% window, at least 200 cells, loess-smoothed in log–log space and constrained to be non-increasing with depth). Cells with more than 1% viral UMIs and above this background were called DENV-2-positive.

#### Characterization of hepatic subclusters

Cell-cycle phases were scored with the Seurat CellCycleScoring function (Tirosh et al. gene sets). Each hepatic subcluster (≥ 30 cells) was characterized by its composition per sample, technical metrics (UMIs, genes, mitochondrial, ribosomal and nuclear lncRNA fraction), DENV-2 status, curated program and MSigDB Hallmark module scores (msigdbr 7.5.1), one-versus-rest markers (Wilcoxon test) and over-representation of the top 100 markers among Hallmark gene sets (hypergeometric test, Benjamini–Hochberg-adjusted).

#### Differential expression

Counts were summed per sample and cell group (pseudobulk; at least 20 cells) and analysed with edgeR (genes filtered with filterByExpr, TMM normalisation, robust dispersion estimation, quasi-likelihood F-test); genes with FDR < 0.05 and |log2 fold change| > 1 were considered differentially expressed. Hepatocytes and cholangiocytes were analyzed together as one hepatic group in a model with the four conditions, and the four Kupffer groups (Kupffer, Kupffer in infected LO-Mac, IFN-producing and bystander IFN-responding) were analyzed in a single model with an F-test across groups and all pairwise contrasts, with a paired term for the infected replicates whose cells contribute to several groups. DENV-2-positive and -negative hepatic cells within infected cultures were compared in a model paired by sample. Gene Ontology Biological Process enrichment of up- and down-regulated genes was tested separately with clusterProfiler (enrichGO, org.Hs.eg.db; universe, all genes tested; Benjamini–Hochberg adjusted p < 0.05; the 500 most significant genes per direction for comparisons with many differentially expressed genes; redundant terms collapsed with a similarity cutoff of 0.7). Curated M1- and M2-like macrophage signatures ^69–72^, with the interferon-inducible M1 genes separated from the inflammatory-cytokine genes, and an interferon-stimulated gene set were scored per cell with Seurat module scores and tested at the pseudobulk level with limma camera.

#### DENV-2 read analysis

Reads aligned to the DENV-2 genome were counted per sample from the alignment files (samtools idxstats) and expressed per million mapped reads. Coverage along the genome was computed with deepTools bamCoverage (1-nt bins) and summarized in 50-nt bins. To test whether viral reads arise from oligo(dT) priming at internal A-rich stretches, the DENV-2 sequence was searched for runs of at least four adenines, and for each infected sample the Spearman correlation was calculated between the coverage in each bin and the number of A runs beginning within the following 400 nucleotides; significance was assessed with 1,000 permutations in which the A-run positions were circularly shifted.

#### Software

Analyses were performed in R 4.4.3 with Seurat 5.5.1, scDblFinder 1.23.4, edgeR 4.4.0, limma 3.62.1, clusterProfiler 4.14.0, org.Hs.eg.db 3.20, msigdbr 7.5.1 and ComplexHeatmap 2.22.0, and in Python.

### DENV genotype frequencies

Collection dates and genotype assignments of dengue virus genomes were obtained from the Nextstrain dengue build ^47^, which is based on GenBank sequences, on August 12, 2026. Genomes without a genotype assignment among the 20 named DENV genotypes or without a collection year were excluded, and genomes collected from 1960 onward were used (3,806 of 3,863 genomes). The relative frequency of each genotype was estimated globally, without geographic stratification, by kernel-weighted proportions: at monthly time points, each genome was weighted by a Gaussian kernel (standard deviation of 1 year) centered on that time point, and the frequency of each genotype was calculated as its share of the total weight, so that frequencies sum to one at every time point. Frequencies were plotted as a stacked area chart in R with ggplot2.

### Statistics

Infectious titers (PFU/mL) were analyzed on a log10 scale, with values at or below the detection limit set to 1, by two-way ANOVA (condition × time, type II sums of squares) followed by per-time-point comparisons of LO-Mac with LO using the pooled error term and Šídák correction across time points. Titers of the four serotypes were compared at each time point by one-way ANOVA on log10 values, with Šídák-corrected pairwise comparisons. Albumin, urea and CYP3A4 were compared between LO and LO-Mac at each time point by Welch’s t-test with Šídák correction, and the area under the curve of reporter signals (trapezoidal rule) by Welch’s t-test or, for several doses against one control, by Dunnett’s test. Viral RNA of wild-type and reporter virus was compared by Welch’s t-test on log10 values with Holm correction. Cytokine concentrations of LO and LO-Mac were compared at each time point by Welch’s t-test on log10(pg/mL + 1) with Benjamini–Hochberg correction. The proportion of DENV-2-positive cells per population was compared between conditions with a quasibinomial generalized linear model on the numbers of positive and negative cells per replicate culture (n = 2 per condition). Interferon-stimulated gene (ISG) module scores of cells were compared between groups with the Wilcoxon rank-sum test, with Benjamini–Hochberg correction. Differential expression was tested with edgeR quasi-likelihood F-tests (FDR < 0.05) and gene sets with limma camera, as described above. Associations were assessed with Pearson correlation (reporter fluorescence and viral RNA) and Spearman rank correlation (ISG score and viral load per replicate; DENV-2 read coverage and A-run density, with permutation-based p-values).

Analyses were performed in R 4.4.3 with Seurat 5.5.1, scDblFinder 1.23.4, edgeR 4.4.0, limma 3.62.1, clusterProfiler 4.14.0, ComplexHeatmap 2.22.0, msigdbr 7.5.1 and ggplot2 4.0.3, with CellBender 0.3.2 for ambient RNA removal, and in Python 3.12.15 with SciPy 1.18.1 and statsmodels 0.15.0.

